# Holotomographic estimation of doxorubicin sensitivity from summed nuclear volume in living colorectal cancer organoids

**DOI:** 10.64898/2026.12.06.767049

**Authors:** Sin-Hyoung Hong, HongHoa Hoang, Dongmin Ryu, Hoyeon Lee, Junhyung Park, Hyunseok Min, Sumin Lee, YongKeun Park

## Abstract

Drug sensitivity estimates depend on when and how the response is measured. Conventional endpoint assays preclude repeated measurements in the same specimen, while longitudinal imaging based on organoid size provides limited information about cellular responses within the tissue. Here, we present a label-free method for constructing time-resolved dose–response curves and estimating the half-maximal inhibitory concentration (IC_50_) from three-dimensional nuclear measurements in living organoids. We combine holotomography with AI-based nuclear segmentation to quantify the summed nuclear volume of individual organoids at successive time points without fluorescent labelling or sample destruction. Applying this approach to colorectal cancer organoids exposed to doxorubicin, we found that the nuclear volume-based IC_50_ decreased approximately threefold between days 2 and 3. Simultaneous measurements of nuclear and whole-organoid volumes further revealed that organoids could continue to expand even as their summed nuclear volume declined, resulting in markedly different estimates of drug sensitivity. Our approach enables longitudinal assessment of drug sensitivity at cellular resolution within intact organoids and reveals response dynamics that conventional endpoint or size-based measurements can overlook.

## Introduction

Human organoids retain tissue architecture and organ-specific functions that researchers can use to study drug toxicity and patient-specific treatment responses [1]. Liver organoids, for example, show compound-specific changes in albumin secretion [2], and colorectal tumour organoids capture differences in drug sensitivity across patients [3]. In metastatic gastrointestinal cancers, responses in patient-derived organoids have mirrored clinical responses to some treatments [4], with predictive performance depending on the regimen [5]. A bottleneck in both applications is seeing when a response begins inside a living organoid. Fixation and staining reveal cellular detail at a chosen endpoint, but each time point requires a different specimen. Conventional brightfield time-lapse imaging can follow the same organoid for days, yet changes in its projected outline reveal little about individual nuclei deep within the tissue.

This gap matters when a drug slows cell proliferation before an organoid stops expanding. The half-maximal inhibitory concentration (IC_50_) depends on the readout and the time of measurement, and values based on cell counts also depend on how rapidly untreated cells divide [6, 7]. Screens have combined well-level viability measurements with organoid counts and size to distinguish responses to kinase inhibitors [8]. An endpoint adenosine triphosphate (ATP) assay pools the signal from all organoids in a well. Brightfield methods such as SWIFT track individual organoids over time [9–11], but converting a projected outline to volume becomes less reliable as an organoid departs from a sphere [12]. Can we estimate drug sensitivity on successive days from the same living organoids while retaining a record of each organoid’s response?

Label-free quantitative phase imaging has followed biomass accumulation in individual organoids during drug treatment [13, 14]. Holotomography (HT) adds depth information by reconstructing three-dimensional (3D) maps of refractive index (RI) from images acquired under different illuminations [15]. In living intestinal organoids, HT has measured changes in tissue volume and protein mass during cisplatin exposure [16]. In hepatic organoids, it has resolved lipid droplet dynamics [17] and changes in epithelial and luminal structure during expansion and collapse [18]. Neural networks have also segmented individual nuclei in time-lapse RI images of cultured cells [19]. Summing the volumes of nuclei detected in each organoid would provide a repeated measure of its internal response, even when individual nuclei cannot be matched across days.

Here we present a method for constructing time-resolved dose–response curves from the same living organoids without fluorescent labelling. By combining near-infrared HT with AI-based nuclear segmentation, we quantify the summed volume of detected nuclei in successive 3D scans of each organoid. This approach allows us to estimate drug sensitivity longitudinally while following the responses of individual organoids. We apply this method to 76 colorectal cancer organoids to investigate how doxorubicin sensitivity evolves over time and how it depends on the choice of readout. The IC_50_ estimated from summed nuclear volume decreases approximately threefold between days 2 and 3. By simultaneously tracking nuclear and whole-organoid volumes, we further reveal that some organoids continue to expand even as their summed nuclear volume declines. This divergence highlights how changes in organoid size alone can obscure the dynamics of drug responses within the tissue.

## Results

### Serial imaging links each organoid to its baseline

To measure changes from each organoid’s own baseline, we imaged living colorectal cancer organoids on day 0 and returned to the same positions on days 1, 2 and 3 (Fig. 1a). Each imaged sample well received vehicle or one of seven initial doxorubicin concentrations from 0.5 to 50 μM. Each organoid’s first day 0 scan served as its baseline. After the final scan, we measured ATP by lysing the contents of each well.

**Fig. 1.**
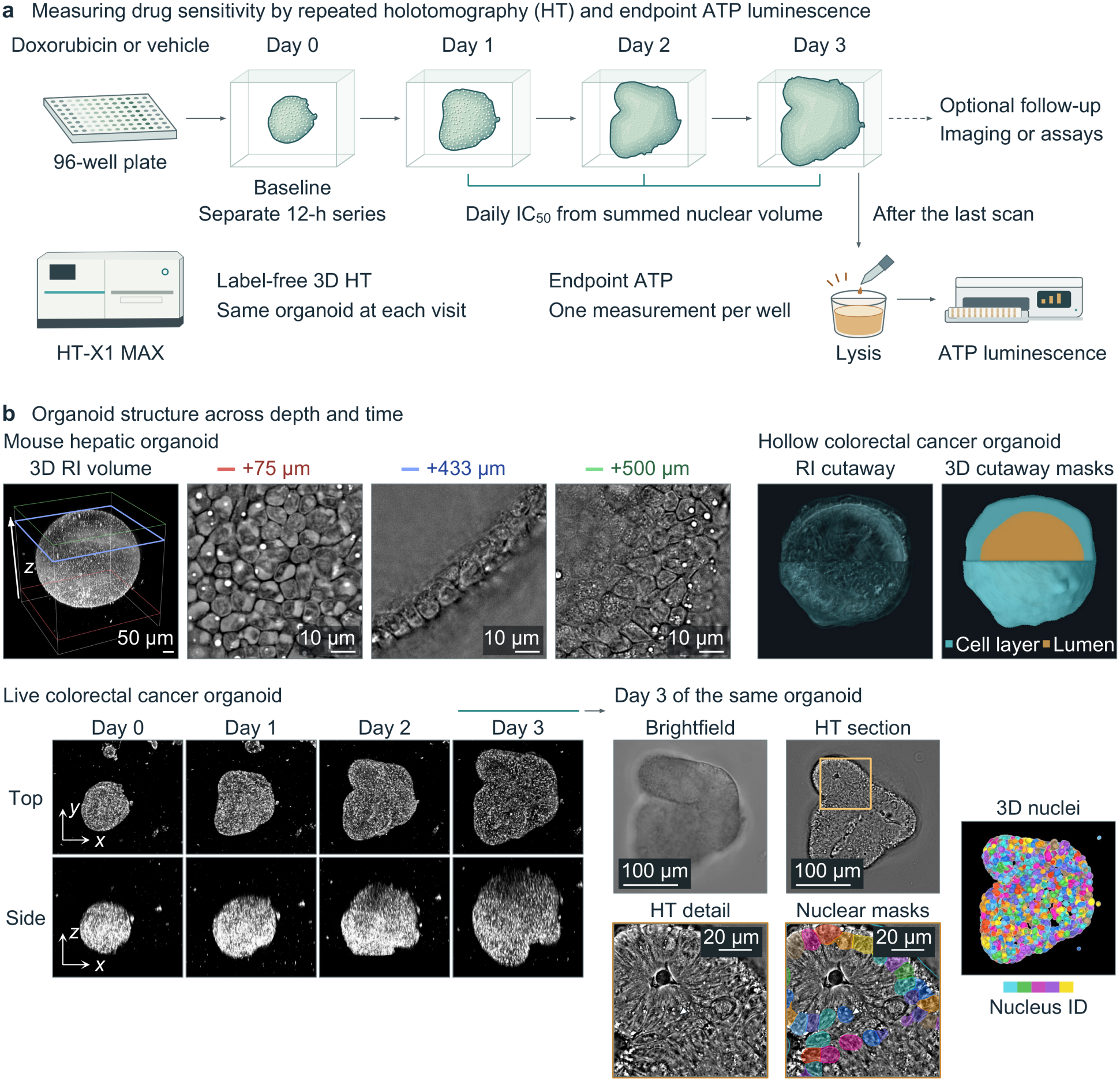
Repeated imaging of living organoids for drug sensitivity measurements. **a**, The first addition of vehicle or doxorubicin defined time zero. Each organoid’s first holotomography (HT) scan on day 0 served as the baseline for days 1, 2 and 3. We summed the volumes of detected nuclei within each organoid and fitted a concentration–response curve to these sums at each follow-up. After the last scan, we assayed adenosine triphosphate (ATP) at one endpoint per well and averaged two luminescence readings. The separate 12-h recording on day 0 did not enter the daily fits. The dashed arrow indicates optional follow-up. **b**, Top left, a mouse hepatic organoid (STEMCELL Technologies) and optical sections at the indicated depths, adapted from Fig. 1C of Tomocube application note TAN-MAX-01. Top right, cutaway views of the colorectal cancer organoid quantified in Fig. 1 of TAN-MAX-02, showing the cell layer and lumen separately. Neither example contributed to the drug-response estimates. Below, top and side views follow one living colorectal cancer organoid. Enlargements of the boxed region on day 3 show the refractive index (RI) section with and without nuclear masks. Colours distinguish nuclei within the scan.

The examples in Fig. 1b show the structures visible at different scales. In a mouse hepatic organoid, internal structures were visible in optical sections as deep as 500 μm from the base of the acquired volume. In a hollow colorectal cancer organoid, the cell layer and main lumen occupied 1.29 × 10^6^ and 1.19 × 10^6^ μm^3^, respectively. The lumen therefore accounted for nearly half of the volume enclosed by its outer boundary. The lower panel follows a living colorectal cancer organoid over four days. A day 3 optical section locates individual nuclei in the cell layer, and the corresponding segmentation shows their distribution in 3D.

### Image quality and organoid selection affect nuclear measurements

To measure the nuclear sum in each organoid, we segmented nuclei in each RI plane using that plane and its two neighbours. We linked detections across planes and assigned them to their parent organoid (Fig. 2a–c). Across 14 development volumes with Hoechst-derived masks, the direct 2.5D model used on the drug plate had pooled detection F_1_ scores of 0.422 and 0.188 at 3D intersection-over-union thresholds of 0.3 and 0.5, respectively. Against 525 manually annotated nuclei in five planes of a separate dense colorectal cancer organoid, centroid matching gave F_1_ scores of 0.499 for this model and 0.758 for a two-stage comparator. Across 29 patches, pooled F_1_ rose from 0.220 in the lowest sharpness group to 0.640 in the highest (Fig. 2d and Supplementary Table 11). These benchmarks leave the error in summed nuclear volume on the drug plate unresolved.

**Fig. 2.**
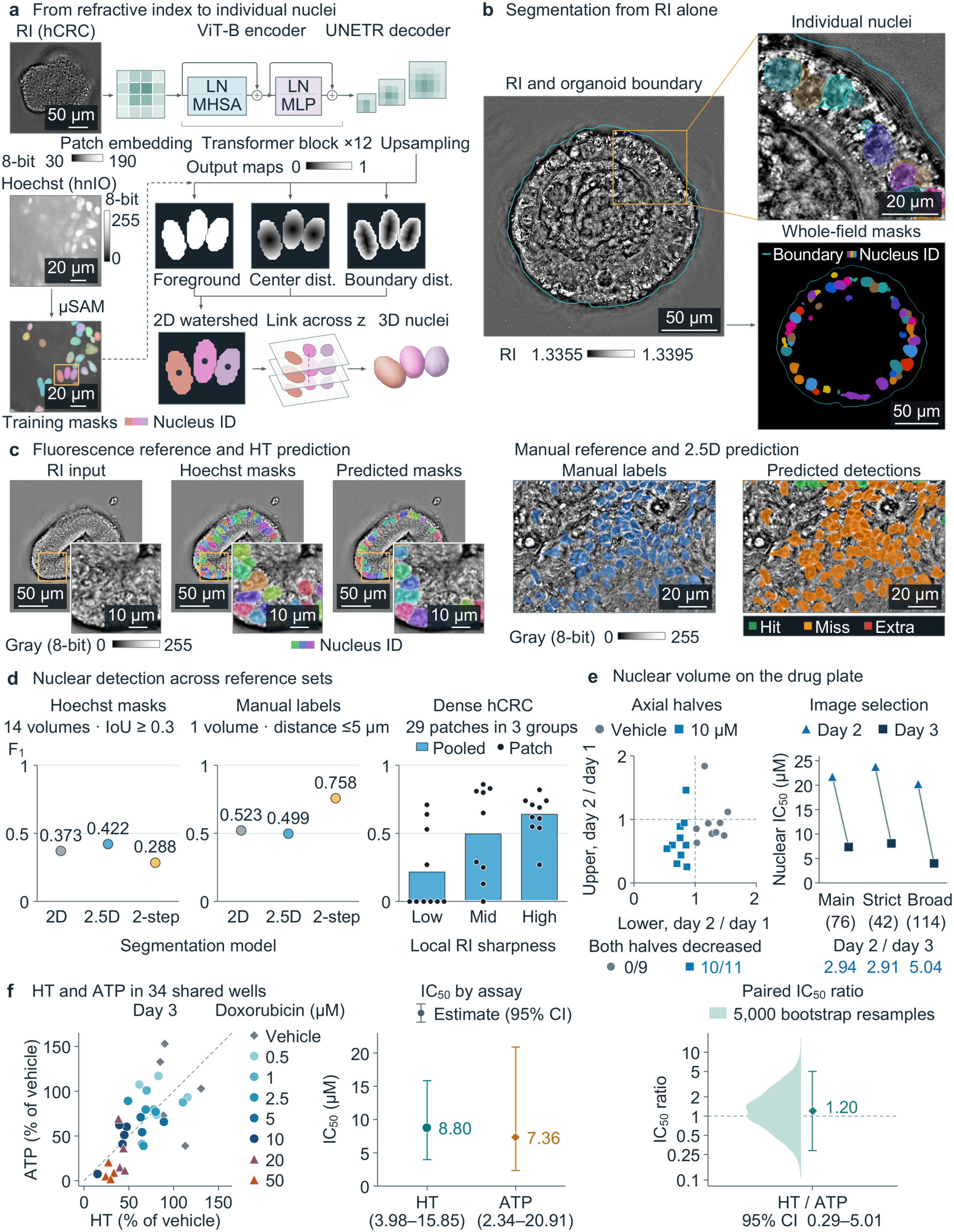
Detection benchmarks and sensitivity of the summed nuclear volume readout. **a**, The refractive index (RI) image shows a human colorectal cancer organoid (hCRC). The Hoechst image and Segment Anything for Microscopy (μSAM) labels show a separate human intestinal organoid (hnIO). The base Vision Transformer (ViT-B) encoder uses layer normalisation (LN), multi-head self-attention (MHSA) and a multilayer perceptron (MLP). The UNet Transformers (UNETR) decoder predicts maps for watershed segmentation. **b**, Outer and nuclear masks inferred from RI. **c**, Fluorescence-derived and manual references with predictions. **d**, Each point at left and centre gives one model’s pooled F_1_ score. We matched nuclei by three-dimensional (3D) intersection over union (IoU) of at least 0.3 in 14 development volumes (left) or by centroid distance of at most 5 μm in five planes of one dense organoid (centre). At right, bars show pooled scores and dots show scores for 29 individual patches grouped by sharpness. **e**, Left, day 2 to day 1 nuclear volume ratios in both axial halves of each organoid. Dashed lines mark no change. Right, nuclear IC_50_ estimates on days 2 and 3 for overlapping cohorts of 76 complete, 42 strictly filtered and 114 more broadly eligible organoids. The last cohort includes truncated images. Numbers below give day 2 to day 3 ratios. **f**, Day 3 holotomography (HT) and adenosine triphosphate (ATP) responses in 34 shared wells, including five vehicle wells. The diagonal marks equality. Points and bars show estimates and 95% percentile intervals. Shading shows the distribution of the paired IC_50_ ratio in 5,000 bootstrap draws.

On the drug plate, we divided each organoid at its axial midpoint. Between days 1 and 2, the nuclear sum fell in both halves in 10 of 11 organoids at 10 μM and in none of nine vehicle controls. In seven controls only the upper sum fell (Fig. 2e and Supplementary Table 3). Among the 48 organoids with regional measurements at all four visits, vehicle growth differed between halves. At 50 μM, both halves retained about half their baseline nuclear volume on day 3 (Supplementary Table 12).

We next asked how image selection affected the concentration that halved the nuclear response relative to vehicle (IC_50_). The day 2 to day 3 IC_50_ ratio was 2.94 in 76 complete tracks and 2.91 in the 42 tracks that passed stricter checks at all four visits. Allowing truncated images increased the ratio to 5.04 in 114 tracks (Fig. 2e). Excluding small detections from the 76 complete tracks gave ratios of 2.95–3.02 (Supplementary Tables 9 and 11).

For the ATP comparison, we aggregated HT measurements by well for all 86 eligible organoids on day 3. This analysis included organoids without complete four-day trajectories. Across the 34 shared wells, the day 3 IC_50_ was 8.80 μM for nuclear volume and 7.36 μM for ATP. The HT-to-ATP ratio was 1.20, with a 95% confidence interval (CI) of 0.29–5.01 (Fig. 2f). The correlation between the log readouts fell from 0.745 to 0.346 after centring within concentration groups and varied with individual wells (Supplementary Table 14). Supplementary Fig. 2 shows the separate fits to all eligible samples.

### Summed nuclear volume yields time-dependent estimates of doxorubicin sensitivity

To separate changes over time from changes in which organoids remained measurable, we restricted the daily analysis to 76 organoids in 33 wells with all four scans (Fig. 3a,b). In the illustrated vehicle control, summed nuclear volume reached 1.98 times baseline on day 3. In the 10 μM example, it rose to 1.39 times baseline on day 1 and then fell to 0.84 on day 3. Both the early increase and its reversal were visible in the same organoid.

**Fig. 3.**
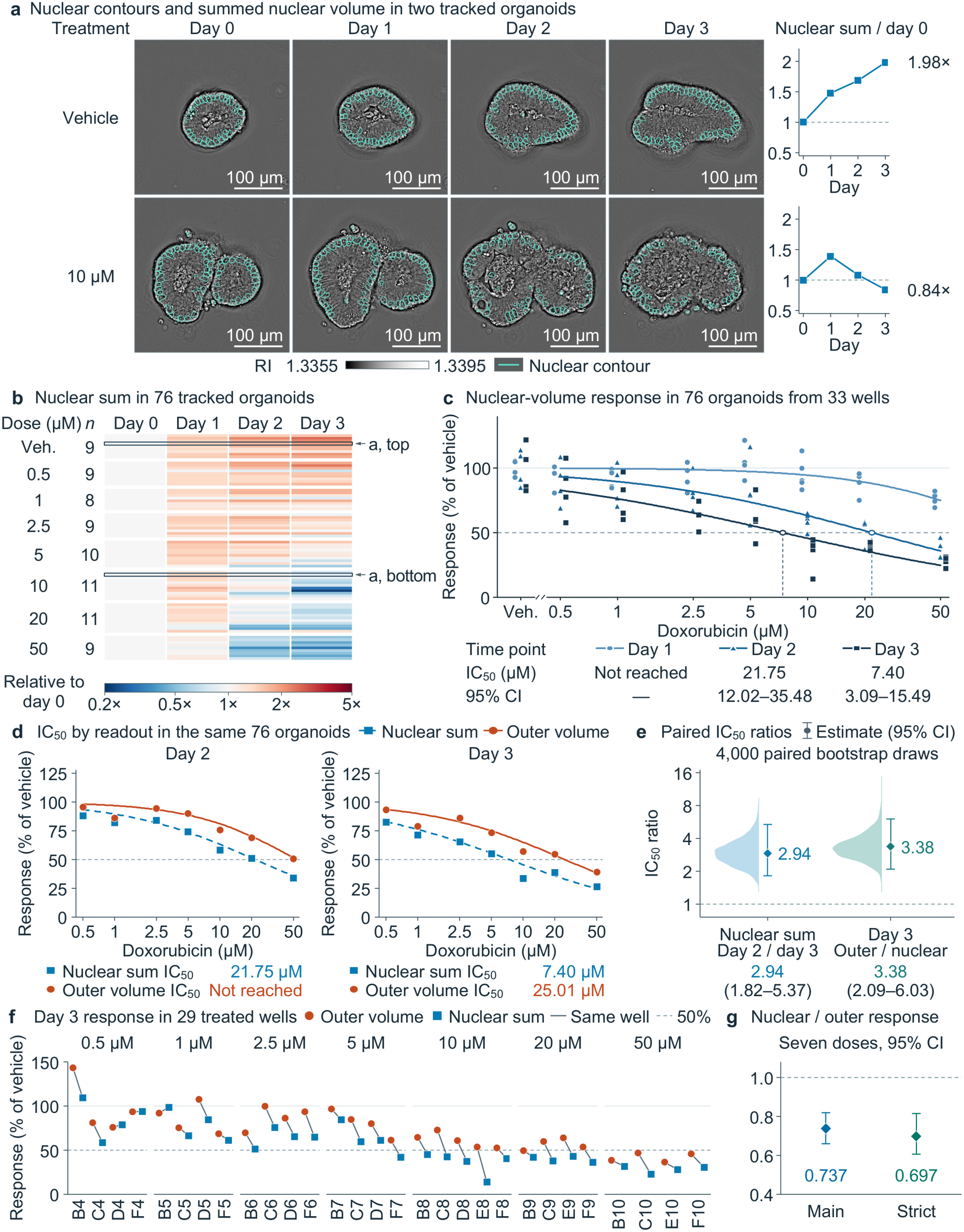
Doxorubicin sensitivity depends on measurement day and readout in the same organoids. **a**, Serial refractive index (RI) sections, nuclear contours and nuclear volume sums in two organoids. Scale bars, 100 μm. **b**, Nuclear sum relative to baseline. Rows represent 76 organoids from 33 wells. Outlines identify the two examples in a. **c**, Geometric means within each well on days 1, 2 and 3. The day 1 fit remained above 50% of vehicle. **d**, Geometric means across organoids at each concentration. Lines in c and d show fits to individual responses normalised to the same-day vehicle group. **e**, Paired IC_50_ ratios. Diamonds and bars indicate estimates and 95% percentile intervals. Shading shows 4,000 hierarchical bootstrap draws. **f**, Lines connect the two responses in each treated well, normalised to the corresponding geometric mean across four vehicle wells. Dashed horizontal lines in **c**, d and f mark 50% of vehicle. **g**, Geometric mean of the day 3 nuclear-to-outer response ratio across seven equally weighted concentrations. The main and strict cohorts contributed 29 and 23 treated wells and four and three vehicle wells, respectively. Bars show 95% percentile intervals from 20,000 whole-well draws within concentration. Dashed lines in e and g mark equality. All wells were on one plate.

On day 1, the geometric mean nuclear-volume response at 50 μM was 74.5% of vehicle. The fitted curve remained above 50% throughout the tested range (Fig. 3c). The nuclear-volume IC_50_ was 21.75 μM (95% CI, 12.02–35.48 μM) on day 2 and 7.40 μM (95% CI, 3.09–15.49 μM) on day 3. The paired day 2 to day 3 ratio was 2.94 (95% CI, 1.82–5.37) (Fig. 3e).

We then fitted outer volume in the same 76 organoids, using the same model and each compartment’s own vehicle reference (Fig. 3d). At 50 μM on day 2, the geometric mean response was 34.3% of vehicle for summed nuclear volume and 50.9% for outer volume. The fitted outer-volume curve did not reach half the vehicle response within the tested range. This result was sensitive to plate composition, as the curve crossed 50% in two of five analyses that each omitted one plate row (Supplementary Table 5).

On day 3, the outer-volume IC_50_ was 25.01 μM (95% CI, 8.32–56.23 μM), 3.38 times the nuclear estimate (paired 95% CI, 2.09–6.03, Fig. 3d,e). The upper limit for outer volume exceeded the highest dose tested. The ratio ranged from 2.85 to 4.38 across row omissions and from 3.12 to 3.88 across well omissions. Fitting a free lower asymptote or interpolating between observed responses preserved both rankings. When we omitted 50 μM, neither the day 2 nuclear curve nor the day 3 outer curve reached 50% of vehicle within the remaining range (Supplementary Tables 5 and 13).

We compared the responses directly within each well, without fitting a curve. On day 3, the nuclear response was lower than the outer response in 26 of 29 treated wells (Fig. 3f). When we gave each concentration equal weight, the geometric mean ratio of the normalised nuclear response to the normalised outer response was 0.737 (95% CI, 0.660–0.819). Under the stricter criteria, the ratio was 0.697 (0.606–0.815), with a lower nuclear response in all 23 treated wells (Fig. 3g).

At 10 μM, the geometric means across five wells were 33.7% of vehicle for nuclear volume and 60.5% for outer volume. The nuclear response was lower in each well under both the primary and broader selection rules. Whether the responses lay on opposite sides of 50% depended on selection. All five wells met this criterion in the primary cohort and one did when we included truncated images (Supplementary Tables 10 and 13).

Organoids excluded from the main cohort tended to be larger at baseline. Including truncated images shifted the day 3 nuclear estimate from 7.40 to 4.02 μM (Supplementary Fig. 1a,b). Giving wells equal weight in the primary cohort yielded a nuclear IC_50_ ratio of 3.07 between days and an outer-to-nuclear ratio of 3.62 on day 3. Excluding the one track with two missing distance entries preserved the ordering in 26 of 29 treated wells (Supplementary Tables 1 and 8–11).

We also checked the recorded stage coordinates for all 228 follow-up scans. Each scan was closest to its assigned baseline position within the well. Restricting the analysis to 72 organoids with a recorded displacement of at most 30 μm at every follow-up and no proximity flag retained all 33 wells. The day 2 to day 3 nuclear IC_50_ ratio was 2.84 and the day 3 outer-to-nuclear IC_50_ ratio was 3.62. The nuclear response was lower in 27 of 29 treated wells (Supplementary Table 9).

### Summed nuclear volume can fall while an organoid continues to enlarge

To understand why summed nuclear volume gave a lower day 3 IC_50_ than outer volume (Fig. 3d,e), we compared their trajectories in individual organoids. At each visit, we segmented nuclei throughout the 3D volume. Serial RI sections show the resulting masks in one organoid exposed to 10 μM doxorubicin (Fig. 4a). Between days 1 and 2, 30 of 67 treated organoids enlarged while their summed nuclear volume fell (Fig. 4b). Comparing baseline with day 3 captured this divergence in 18 of the 30 and missed it in 12. Nine other organoids showed this pattern only over days 0–3 and 28 in neither window. Two of nine vehicle controls showed it only over days 1–2.

**Fig. 4.**
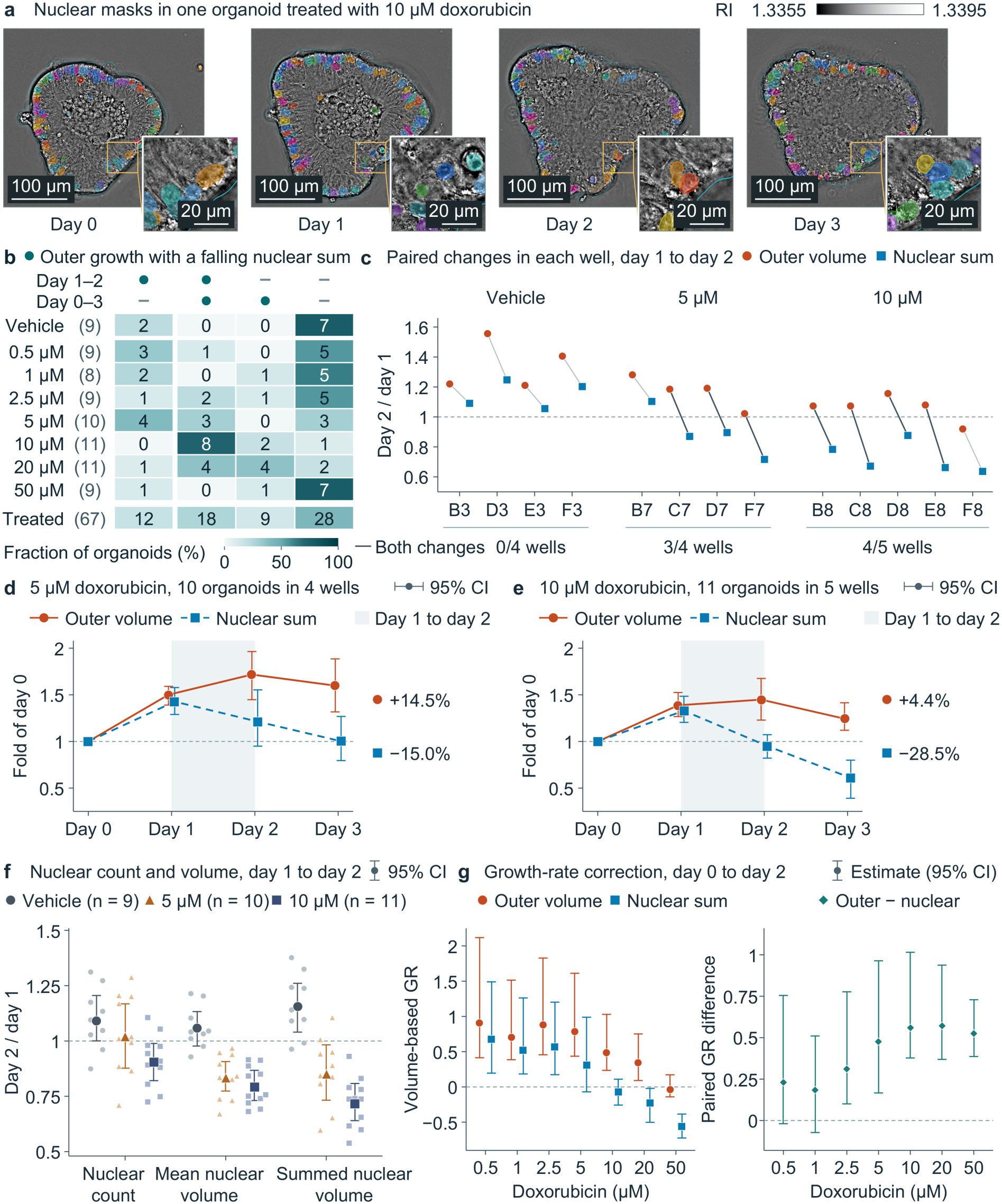
Outer growth and nuclear-volume decline across observation windows. **a**, Serial refractive index (RI) sections at 10 μM. Scale bars, 100 μm and 20 μm (insets). **b**, In each column, a filled circle (•) indicates that outer volume rose while summed nuclear volume fell over the indicated interval. A dash (–) means that at least one of these criteria was not met. Cells show organoid counts, with row totals in parentheses. Colour shows the fraction in each row. The treated row pools 67 organoids across seven doses. **c**, Each line joins the two geometric mean fold changes in a well from day 1 to day 2. Dark lines indicate wells in which outer volume increased while summed nuclear volume decreased. **d**,**e**, Geometric means across organoids relative to baseline at 5 and 10 μM. Percentages refer to the shaded interval. **f**, Day 2 to day 1 ratios of nuclear count, mean volume and their product. Small symbols show organoids and large symbols show geometric means. **g**, Volume-based growth rate inhibition (GR) and paired differences for all seven doses, days 0–2. Bars in **d–g** show pointwise 95% percentile confidence intervals (CIs) from 10,000 hierarchical draws. The 76 complete tracks include nine vehicle organoids in four wells, ten at 5 μM in four wells and eleven at 10 μM in five wells.

At 5 μM, seven of ten organoids showed this divergence between days 1 and 2. A comparison of baseline and day 3 alone would have missed four of the seven. At 10 μM, the intermediate scans established the timing of the decline. Summed nuclear volume fell between days 1 and 2 in all 11 organoids. The eight that continued to enlarge also showed the divergence over days 0–3 (Supplementary Tables 4 and 6).

The same pattern emerged in the geometric mean fold changes within wells (Fig. 4c). Over days 1–2, outer volume rose and summed nuclear volume fell in three of four wells at 5 μM, four of five at 10 μM and none of four vehicle wells (Supplementary Table 2). Seven of 29 treated wells showed this divergence only over days 1–2. Requiring both changes to exceed 5% in magnitude reduced that count to two (Supplementary Table 6).

At 5 and 10 μM, the geometric means of both volumes rose through day 1 and then diverged (Fig. 4d,e). At 5 μM, outer volume rose a further 14.5% from day 1 to day 2 while summed nuclear volume fell by 15.0%. The day 2 nuclear sum was still 21.2% above baseline (fold change, 1.212, 95% CI, 0.949–1.553). Comparing days 0 and 2 alone would have missed the reversal. The 95% CI for the day 2 to day 1 nuclear ratio excluded one with equal weight per organoid (0.732–0.983) but included one with equal weight per well (0.751–1.041, Supplementary Information). At 10 μM, the nuclear sum fell by 28.5% (fold change, 0.715, 95% CI, 0.640–0.808). The estimated 4.4% rise in outer volume was compatible with no change (1.044, 95% CI, 0.957–1.140).

Segmenting individual nuclei allowed us to separate the contributions of nuclear count and mean volume (Fig. 4f). At 5 μM, the nuclear sum fell from day 1 to day 2 as mean volume per detected nucleus decreased to 0.833 of its day 1 value. The count changed little (1.019-fold). At 10 μM, both components declined. The count fell to 0.904 and mean volume to 0.791 of their day 1 values. With equal weight per well, the day 3 count and mean volume at 10 μM were 48.2% and 69.9% of vehicle, respectively. Their product gave the nuclear response of 33.7% of vehicle (Supplementary Table 10).

Outer and summed nuclear volumes grew at different rates in vehicle controls. We therefore calculated volume-based growth rate inhibition (GR) for each compartment over days 0–2 (Fig. 4g). Even after this correction, the nuclear measure showed greater growth inhibition (lower GR) at all seven doses. Pointwise 95% CIs for the paired difference (outer GR minus nuclear GR) included zero at 0.5 and 1 μM and excluded zero from 2.5 through 50 μM. At 5 and 10 μM, the differences were 0.48 (95% CI, 0.17–0.96) and 0.56 (95% CI, 0.38–1.02), respectively.

Of the three daily intervals, days 1–2 showed the largest estimated GR difference at both doses. It was 0.90 at 5 μM (95% CI, 0.56–1.57) and at 10 μM (95% CI, 0.67–1.30). At lower doses, estimates were sensitive to vehicle growth and had wide CIs (Supplementary Fig. 1c–e and Supplementary Table 7).

We tested whether the day 2 nuclear response helped predict day 3 ATP in 38 wells. Withholding one well at a time, a model using concentration, baseline tissue load and day 2 outer GR gave a root mean squared error of 0.666 for log ATP. Adding the nuclear response increased the error to 0.697. Holding out entire plate rows gave the same direction of change (Supplementary Table 14). When we omitted concentration from both models, adding the nuclear response reduced the error from 0.840 to 0.713 in the held-out wells (Supplementary Methods).

### Drug responses diverge across projected area, organoid volume and nuclear volume

To test whether projected area tracked changes in outer volume, we compared 3D scans of 85 organoids from 33 wells at baseline and on day 3. At 50 μM doxorubicin, one organoid spread laterally as its side profile thinned (Fig. 5a). Five of ten organoids at this dose gained projected area while losing outer volume, a pattern seen in all four wells (Fig. 5b). Across these wells, mean occupied axial thickness fell to 0.83 of baseline (95% CI, 0.74–0.93). We then asked whether this discrepancy extended beyond these five organoids. For each organoid, we predicted the change in volume from the change in projected area assuming equal scaling in all three dimensions (isotropic scaling). The geometric mean ratio of observed to predicted volume was 1.02 (95% CI, 0.98–1.05) for vehicle and remained close to one at the four lowest doxorubicin concentrations. It reached a minimum of 0.81 (95% CI, 0.74–0.89) at the highest concentration (Fig. 5c). At this dose, all ten organoids had smaller volumes than predicted, including the five whose projected area and outer volume changed in the same direction.

**Fig. 5.**
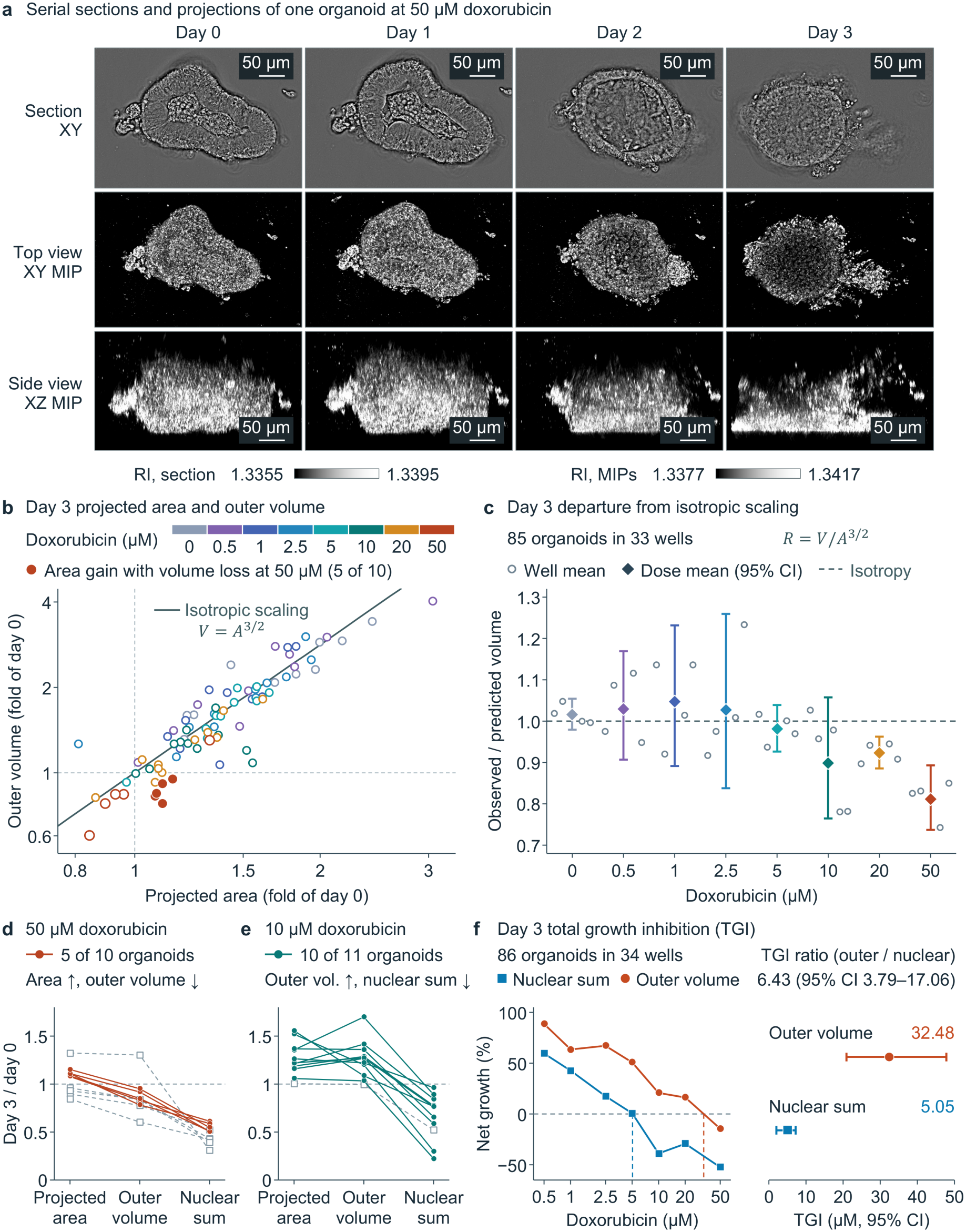
The concentration for zero net growth differs between compartments. **a**, Serial refractive index (RI) sections and top and side maximum-intensity projections (MIPs) of an organoid at 50 μM. Scale bars, 50 μm. **b**, Day 3 projected area and outer volume relative to day 0. The colour scale shows dose. The solid line shows isotropic scaling. Filled circles mark the five organoids at 50 μM that gained area and lost volume. **c**, Observed volume divided by the isotropic prediction. Open circles show geometric means within wells. Diamonds and bars show geometric means across wells and 95% confidence intervals (CIs) at each dose. **d**,**e**, Each line connects three readouts from one organoid. Coloured lines with filled circles mark area gain with outer-volume loss at 50 μM (five of ten organoids in four wells, **d**) and outer-volume gain with loss of summed nuclear volume at 10 μM (ten of eleven in five wells, **e**). Grey dashed lines with open squares show the remaining organoids. **f**, Day 3 net growth. Vertical guides mark the concentration for total growth inhibition (TGI) at the first zero crossing for each volume measure. Horizontal bars show 95% bootstrap CIs. The ratio interval uses 4,873 of 5,000 draws with both crossings in range. Panels **b** and **c** include 85 organoids in 33 wells. Panel **f** includes 86 organoids in 34 wells.

We next asked whether the 3D outline captured the nuclear response within each organoid. At 50 μM, summed nuclear volume declined in all ten organoids. Outer volume also declined in nine, including the five with opposing changes in area and volume (Fig. 5d). At 10 μM, however, summed nuclear volume declined in all eleven organoids while outer volume increased in ten (Fig. 5e). The 3D outline alone therefore missed the decline in summed nuclear volume in these ten organoids.

At this intermediate dose, mean net growth was positive for outer volume and negative for summed nuclear volume. We therefore estimated the concentration for total growth inhibition (TGI), defined as zero net growth, from the first zero crossing of each day 3 concentration–response curve. For the 86 organoids from 34 wells with both measurements, TGI was 5.05 μM for summed nuclear volume (95% CI, 2.03–7.22 μM) and 32.48 μM for outer volume (95% CI, 20.91–47.82 μM) (Fig. 5f). TGI is defined relative to each organoid’s starting volume, whereas the daily IC_50_ is the concentration at which the response is half that of the same-day vehicle group. The estimated TGI for outer volume was 6.43 times that for summed nuclear volume (95% CI, 3.79–17.06).

## Discussion

We combined near-infrared HT with AI-based nuclear segmentation to construct dose–response curves on successive days from the same living organoids without fluorescent labelling. Each 3D scan provided paired measurements of outer volume and the summed volume of detected nuclei. Because we retained each organoid’s trajectory at its assigned concentration, we could trace changes in the fitted curves back to individual organoids. In a fixed cohort of 76 colorectal cancer organoids, the doxorubicin IC_50_ estimated from summed nuclear volume fell nearly threefold between days 2 and 3. The individual trajectories revealed that the nuclear sum could begin to fall while the organoid continued to expand.

An endpoint ATP assay pools the signal from all organoids in a well and consumes the sample. The day 3 IC_50_ estimates from HT and ATP were similar, although the CI for their ratio was too wide to establish equivalence (Fig. 2f). Once dose, initial tissue load and outer growth were known, the day 2 nuclear response did not improve prediction of day 3 ATP. Imaging provided information about when and where the response emerged. Cellos quantified drug-induced changes in organoid and nuclear morphology using fluorescently labelled nuclei [20] and a 3D star-convex model [21]. Light-sheet imaging has traced cell lineages in intestinal organoids [22], and Pirone and colleagues segmented nuclei in 3D RI maps of unstained cancer cells in flow [23]. Here, we could measure the nuclear response repeatedly within intact organoids (Figs. 1 and 2). We segmented the nuclei anew at each visit, so following an organoid did not require matching individual nuclei across days.

Intermediate scans revealed reversals that comparisons with baseline missed. At 5 μM, the geometric mean of summed nuclear volume rose through day 1 and then fell while the organoids continued to expand. On day 2, the nuclear sum was still above baseline (Fig. 4d). Across doses, 12 of the 30 treated organoids that enlarged while their nuclear sum fell between days 1 and 2 showed no such divergence between baseline and day 3 (Fig. 4b). Timing also determined whether we could estimate an IC_50_ within the tested range. On day 1, the fitted nuclear response remained above half the vehicle response even at the highest dose (Fig. 3c). The IC_50_ on subsequent days reflected both the response of treated organoids and the continued growth of vehicle controls. Curve slopes and maximum effects provide information beyond this midpoint [24]. Live- and dead-cell measurements can further separate growth arrest from cell death over time [25]. The importance of sampling time is also evident in studies of organoid metabolism [26], live-cell counts [27] and single-cell mass [28].

The nuclear sum captured an early response that a count alone would largely have missed. At the lower of the two doses in Fig. 4d,e, the mean volume per detected nucleus fell between days 1 and 2 while the count changed little. At the higher dose, both fell (Fig. 4f). Organoid volume and fluorescent live-cell counts gave similar growth-rate responses in two other colorectal cancer organoid models [29]. After we accounted for growth of each compartment in vehicle controls, estimated growth inhibition was greater for summed nuclear volume than for outer volume at all seven doses, with wider CIs at low doses (Fig. 4g). On day 3, the IC_50_ based on outer volume was 3.38 times that based on the nuclear sum. This difference was also evident without fitting a curve. The normalised nuclear response was lower in 26 of 29 treated wells (Fig. 3f,g).

An organoid’s outline can obscure a drug response in two ways. First, shape changes can make a projection a poor guide to volume [12]. Imaging has revealed regenerative states in intestinal organoids [30] and cystic reorganisation after MEK inhibition in colorectal cancer organoids [31]. At 50 μM doxorubicin, five of ten organoids gained projected area while losing outer volume (Fig. 5a,b). All ten had smaller volumes than predicted under isotropic scaling (Fig. 5c). Thus, even when area and volume changed in the same direction, the projection could overstate the volume retained. Second, the 3D boundary can expand as the nuclear sum falls. At the highest dose, both volumes declined in nine of ten organoids (Fig. 5d). At 10 μM, however, ten of eleven organoids enlarged while their nuclear sum fell (Fig. 5e). In the 86 organoids with both measurements, the concentration for zero net growth from baseline (TGI) was 6.43 times as high for outer volume as for the nuclear sum (Fig. 5f). This threshold describes net change in volume and cannot establish arrest of cell division.

Interpreting a decline in the nuclear sum requires knowing which nuclei remain detectable. After doxorubicin exposure, differences in survival between cell types can shift mean nuclear volume in spheroids [32]. Doxorubicin has also been associated with nuclear shrinkage in cardiomyoblasts [33] and enlargement in L929 cells [34]. Other perturbations have been associated with larger nuclei [35] or smaller nuclear cross-sections [36]. Distinguishing shrinkage, fragmentation and selective cell loss would require independent evidence of cell fate. RI classifiers trained against experimentally defined states offer one approach [37]. Detection varied with image sharpness (Fig. 2d). Variation in contrast or tissue architecture with depth could also explain regional differences in response (Fig. 2e). Larger organoids were less likely to remain eligible, and including truncated images changed the absolute estimates. Stricter selection preserved the temporal shift, but treatment-dependent changes in nuclear contrast could bias it. In a sensitivity analysis, assuming 70% recovery of the nuclear sum only in treated organoids on day 3 reduced the day 2 to day 3 ratio of half-response concentrations from 2.94 to 0.95 (Supplementary Table 12). We did not measure this recovery fraction. Aberration correction [38] and correlative fluorescence and RI tomography [39] could help assess this error. We tested one drug in one organoid line on a single plate, where dose and column position were inseparable.

In this model, the interval between days 1 and 2 revealed a decline in summed nuclear volume while many organoids were still expanding. Identifying such intervals could guide the timing of independent cell-fate measurements. By linking daily dose–response curves to the trajectories of individual living organoids, label-free 3D imaging showed when the nuclear response diverged from tissue growth and how this divergence shaped estimates of drug sensitivity.

## Methods

### Ethics Statement

We purchased the human organoids from Merck (Sigma-Aldrich), including the colorectal cancer line POP.174.G1 (SCC734) used for the drug-response experiment. We analysed no patient identifiers or clinical outcomes. The upper left panels of Fig. 1b show images of a mouse hepatic organoid purchased from STEMCELL Technologies. The upper right panels show a human colorectal cancer organoid from a separate imaging series. Neither example contributed to the drug-response curves. The human intestinal organoid used for the Hoechst labels and the manually annotated colorectal cancer specimen in Fig. 2a–d were also separate from the drug-response cohort.

### Organoid culture, plate layout and initial drug concentrations

We used the commercial human colorectal cancer organoid line POP.174.G1, catalogue SCC734 (3dGRO Colorectal Organoids, Sigma-Aldrich/Merck). The supplier lists a 56-year-old male donor, a passing short tandem repeat profile and a negative mycoplasma test for this line. These results describe supplier quality control. We could not link an independent test report to the specific culture used here. We embedded approximately ten organoids per well in Matrigel on one 96-well imaging plate. We assigned five wells in rows B–F to each condition, with vehicle or one initial doxorubicin concentration (0.5, 1, 2.5, 5, 10, 20 or 50 μM) per column. Five additional wells in row G, one per condition from vehicle through 5 μM, contributed to the ATP assay. Drug and vehicle media contained 0.5% dimethyl sulfoxide in 200 μl per well. We defined time zero as the first addition of doxorubicin or vehicle. Each organoid’s first scan on day 0 served as its imaging baseline. We changed the medium after imaging on day 1 and assumed that doxorubicin treatment continued after the exchange (Supplementary Methods). We report initial concentrations and observation days because the records do not specify the concentration in the replacement medium or the exact interval from dosing to the first scan.

### Deep near-infrared holotomography and time-lapse acquisition

All holotomographic imaging used the HT-X1 MAX (Tomocube Inc., Republic of Korea). For the drug plate, the system used 890-nm illumination, a ×25 water-immersion objective (numerical aperture, 1.1) and a condenser with a numerical aperture of 0.54. At each axial plane, the system sequentially projected four illumination patterns onto the sample and recorded the resulting intensity images [40–44]. An inverse-scattering algorithm reconstructed the 3D RI distribution from the full stack of intensity images.

We imaged each organoid in one 500 × 500 μm field (2,272 × 2,272 pixels). The reconstructed voxel spacing was 0.22 × 0.22 × 1.097 μm, and the axial scan range was 300–500 μm according to organoid size. The manufacturer specifies an acquisition time of approximately 15 s for a 500 × 500 × 500 μm volume. For the concentration series, we returned to the baseline positions on days 1, 2 and 3. The additional 12-h recording shown in Fig. 1a was acquired on day 0. Only the four daily observations entered the drug-response fits.

For the serial XY sections in Figs. 3–5, we selected a plane at 40% of organoid height, measured from the base, and fixed the RI display window at 1.3355–1.3395. In Fig. 5a, we rendered the top-view HT maximum-intensity projection (MIP) in perspective (XY MIP). The four renderings share a crop and display window (1.3377–1.3417). We projected along *y* to obtain the XZ MIP, resampled it to 0.88 μm per pixel in both dimensions and used the same RI window. The calibrated XY sections and XZ projections carry scale bars. We measured geometry from volumetric masks.

### Tracking, exclusions and analysis sets

Within each well, we matched each follow-up image to the nearest day 0 position within 100 μm in the lateral plane, with visual review. The selection file identified 115 tracks in 39 wells with four segmented visits. We excluded a pair if the organoid was truncated laterally or axially at either visit. Low contrast alone did not exclude a scan. A replacement track provided a day 3 measurement for one otherwise empty vehicle well. We required positive paired measurements for each readout (Supplementary Tables 1 and 8). Two automated distance entries were blank for one track. We retained the original flags when applying quality criteria and repeated the main comparisons without this track (Supplementary Table 9).

The analysis included scans from folders restored manually after a frame assignment error on day 3. The archived tables do not identify the affected scans, so we could not assess their contribution separately. We matched image identifiers to the acquisition log and recalculated the lateral distance between each follow-up and every baseline position in its well. We also refitted the curves after requiring an original distance entry of at most 30 μm at each follow-up and excluding fields flagged for proximity to another field. These checks assessed position matching but could not verify individual frame assignments.

The day-specific nuclear analyses included 100 organoids in 38 wells on day 1, 90 in 38 wells on day 2 and 86 in 34 wells on day 3, including vehicle. For the longitudinal analysis we required measurements at all four visits (76 organoids in 33 wells, including nine organoids in four vehicle wells). For the analysis retaining truncated acquisitions, we required measurable nuclear sums at baseline and on days 2 and 3 (114 organoids in 38 wells, including all 76 complete tracks). We assessed the effect of excluding each plate row in turn (Supplementary Table 1).

For Fig. 5b,c, we required projected area, outer volume and summed nuclear volume at baseline and on day 3 (85 organoids in 33 wells). The TGI analysis required only the two volumes at both visits (86 organoids in 34 wells, Fig. 5f). For Fig. 5d,e, we used the corresponding dose groups from panel b.

### Segmentation of tissue compartments and individual nuclei

We segmented the drug-plate RI volumes with the Organoid All-in-One workflow in TomoAnalysis 3.0 (Tomocube Inc., Republic of Korea). For the outer mask, we enhanced structures, applied Gaussian smoothing and selected a threshold by Otsu’s method [45]. We removed small objects, filled holes in each section and labelled 3D connected components. A single-stage 2.5D network used each central RI plane and its two neighbours to segment nuclei. We assigned each detected nucleus and its volume to the parent organoid independently at each visit.

We summed the volumes of all detected nuclei assigned to each organoid and divided this sum by the number of detections to obtain the mean volume per detected nucleus. We tracked the organoid across visits. Each scan supplied a new set of nuclear masks, with no attempt to match individual nuclei between days.

### Checks on summed nuclear volume

We compared the day 2 and day 1 nuclear sums in the two axial halves of each organoid. For the strict cohort we required a single parent assignment, no axial boundary contact, no segmentation flag and a recorded lateral displacement of at most 30 μm from baseline at every follow-up. We applied the recorded checks to all six visit pairs (Supplementary Table 11). We also refitted the nuclear response using each half separately, with its own baseline and vehicle reference. In a separate calculation, we divided treated day 3 nuclear sums by assumed recovery fractions of 0.6–1.0 and left all other measurements unchanged (Supplementary Table 12). To assess the effect of detection size, we removed objects below each volume cutoff, recalculated the baseline and vehicle reference and refitted the same 76 tracks (Supplementary Table 9).

For the separate hollow colorectal cancer organoid in Fig. 1b (day 3 at 15 μM doxorubicin), we used the cell-layer and lumen masks corresponding to the cutaway. The cell-layer workflow segmented the tissue wall and filled the outer boundary section by section. Subtracting the cell layer from the filled mask identified the enclosed lumen. We report the segmented cell-layer volume and the volume of the main lumen for this specimen. Concentration–response curves on the drug plate used the nuclear and whole-organoid measurements described above.

For model development, a fine-tuned Segment Anything for Microscopy model generated reference masks from measured Hoechst fluorescence [46]. The direct RI model used a Vision Transformer encoder and a UNETR decoder [47] to predict maps for watershed segmentation [48]. We linked the resulting plane-wise instances along the axial dimension. The Supplementary Information gives preprocessing and model implementation details.

We compared single-plane and three-plane direct RI inference with a two-stage virtual-fluorescence approach (Fig. 2d). Image-translation methods have predicted fluorescence from transmitted-light images [49] and histological stains from RI data [50]. For fluorescence-derived masks we scored 3D instance overlap, as in nuclear-segmentation benchmarks [51]. For the manually annotated dense organoid we scored centroid proximity by one-to-one assignment [52]. The Supplementary Information gives matching thresholds, the score definition and the local-sharpness analysis. These were development datasets.

### Endpoint adenosine triphosphate assay

After imaging on day 3, we prepared the same plate for the CellTiter-Glo 3D assay (Promega). We reduced the medium to 100 μl per well, added 100 μl of reagent, agitated the plate for 5 min and incubated it at room temperature for 25 min. We recorded luminescence twice, approximately 5 min apart, on a SpectraMax Gemini XPS (Molecular Devices) with SoftMax Pro 7.1. From each reading we subtracted the mean signal of five wells containing only Matrigel and medium. We averaged the two corrected readings per well and expressed the ATP response relative to the arithmetic mean of the six vehicle wells. The full analysis included 45 sample wells, including vehicle. We checked the two transcribed readings for all 45 sample wells and five blanks against the archived spreadsheet image. Both sets of background-corrected readings reproduced the values in Supplementary Data 4 (Supplementary Data 5).

### Concentration–response fitting and paired potency comparisons

For each HT readout, we divided the day 1, 2 or 3 measurement by the same organoid’s day 0 value. We expressed each fold change as a percentage of the vehicle geometric mean from the same day and analysis cohort. For Fig. 3c–e, we fitted both readouts in the same 76 organoids using separate day- and compartment-specific vehicle references. At positive doses, we fitted the decreasing function 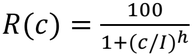 by nonlinear least squares, where *c* is doxorubicin concentration, *I* is the absolute IC_50_ and *h* is the Hill slope. This parameterisation follows the midpoint-and-slope form of a sigmoidal dose–response curve [53]. We fixed the upper and lower responses at 100% and 0%. We constrained the midpoint to 0.01–1,000 μM and the Hill slope to 0.3–6 for the paired fits in Fig. 3. We fitted individual organoid responses for HT in Fig. 3c,d and Supplementary Fig. 2 and one observation per well for ATP. Plotted HT points are geometric means within wells in Fig. 3c and Supplementary Fig. 2 and across organoids at each dose in Fig. 3d. We report a point estimate of IC_50_ only if the fitted curve reached 50% of vehicle between 0.5 and 50 μM. Dotted extensions in Supplementary Fig. 2 show extrapolations.

We used a cluster bootstrap to retain the well as the sampling unit within each dose [54]. We sampled wells with replacement within each concentration, including vehicle, then sampled organoids with replacement within each drawn imaging well. We recalculated vehicle references in each draw and report the 2.5th and 97.5th percentiles as 95% CIs. We used 1,000 draws for each daily eligible HT fit, 500 for each alternative selection in Supplementary Table 8 and 4,000 for the full ATP fit. We planned concentration–response analysis before inspecting the data. We chose summed nuclear volume as the principal imaging endpoint after reviewing the readouts.

For Fig. 2f, we restricted both assays to the same 34 wells, including five vehicle wells. Each well contributed the geometric mean of its organoid fold changes for HT and the background-corrected luminescence for ATP. We normalised HT and ATP to the geometric and arithmetic means of their respective vehicle wells. Each of 5,000 draws retained the ATP measurement of each sampled well and resampled its organoids. We refitted both curves at the well level and divided the HT estimate by the ATP estimate within each draw. We calculated Pearson correlations of log HT fold change and log ATP signal before and after subtracting the corresponding mean log value within each concentration, including vehicle. We repeated the centring after each well omission.

For Fig. 3c–e, we sampled each well and organoid jointly across days and compartments in 4,000 draws. In each draw, we compared the fitted IC_50_ values across days and readouts. We calculated the temporal ratio by dividing the day 2 nuclear estimate by the day 3 nuclear estimate. For the readout ratio, we divided the day 3 outer estimate by the day 3 nuclear estimate. We repeated the temporal comparison in the cohort retaining truncated acquisitions (Supplementary Fig. 1a,b). We also refitted the complete cohort after omitting each well or plate row in turn.

For paired bootstrap refits in Figs. 2f and 3c–e and Supplementary Fig. 1a,b, we minimised the residual sum of squares over IC_50_ values from 0.01 to 1,000 μM in steps of 0.01 on the base-10 logarithmic scale and 60 logarithmically spaced slopes from 0.3 to 6. We retained refits outside the tested range for percentile intervals and tabulated how often the fitted midpoint fell within range. Shading represents Gaussian kernel densities with Scott’s bandwidth on linear concentration or base-10 log ratio scales over the observed bootstrap range. We calculated intervals from the unsmoothed draws. We checked the absolute 50% crossing using a fitted lower asymptote and by interpolation between adjacent concentrations (Supplementary Table 13).

### Direct comparisons within wells

For each readout we divided the geometric mean fold change within each well by the geometric mean across vehicle wells in that cohort (Fig. 3f). We divided the normalised nuclear response by the normalised outer response in each treated well. We averaged these log ratios within each dose and then across the seven doses with equal weights. We exponentiated the result (Fig. 3g). For the 95% percentile interval we resampled whole wells within dose 20,000 times, retaining their paired measurements. We used a common draw of vehicle wells for all doses and recomputed both references each time. We also counted wells in which the two readouts lay on opposite sides of 45%, 50% or 55% of vehicle, with the nuclear response strictly lower. These thresholds describe relative responses. We repeated the comparisons after omitting each vehicle well and refitted the curves using one value per well.

### Paired changes in outer and summed nuclear volume

We divided the final value of each compartment by its value at the start of the window in the same organoid. We required an outer-volume ratio above one and a summed nuclear-volume ratio below one. We tabulated all three successive intervals at all eight doses including vehicle (Supplementary Table 4). For Fig. 4b we cross-classified each organoid by whether it met both criteria from day 1 to day 2 and from day 0 to day 3. We also applied the criteria to geometric mean ratios within each well (Fig. 4c).

We pooled counts across the seven treated groups and kept vehicle separate. We repeated both window classifications requiring an increase and a decrease each greater than 5% or each greater than 10% (Supplementary Table 6). These cutoffs assess sensitivity to small changes. The two windows share organoids and differ in duration.

We calculated geometric means across organoids for the trajectories relative to day 0 (Fig. 4d,e) and for the day 2 to day 1 ratios of nuclear count, mean nuclear volume and their product (Fig. 4f). The percentage changes in Fig. 4d,e refer to day 1. We also averaged log ratios first within each well and then across wells to give each well equal weight. For Fig. 4d–g, we used 10,000 hierarchical bootstrap draws, retaining all measurements from the same sampled organoid across visits and compartments.

For Fig. 4g, we applied the GR transformation of Hafner et al. separately to outer and summed nuclear volumes at all seven positive doses. We calculated the geometric mean fold change *F* among organoids at each dose and the corresponding vehicle fold change *C* for the same compartment and time window. For *C*>1, the volume-based index was

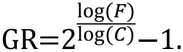

A value of one denotes growth matching vehicle and zero denotes no net change from the start of the window. The main comparison used day 0 to day 2. We repeated the transformation for each consecutive pair of days using that interval’s vehicle growth (Supplementary Fig. 1c–e). We subtracted nuclear GR from outer GR within each of 10,000 paired hierarchical draws per comparison. We excluded draws with nonpositive log vehicle growth in either compartment from the paired differences. Intervals are pointwise, without adjustment for multiple comparisons. These volume-based indices do not directly measure cell division.

### Nuclear counts, size distributions and axial position

For an exploratory comparison of day 1 nuclear counts, we averaged log fold changes within wells and compared the pooled 0.5, 1 and 2.5 μM wells with vehicle-treated wells using a two-sided Welch’s *t*-test. We exponentiated the difference and the limits of its 95% *t* interval. We also evaluated all eligible day 1 pairs and the whole-organoid comparator (Supplementary Information). This test allows unequal between-well variances. Its small-sample approximation assumes approximately normal well means on the log scale. Four vehicle wells in the complete cohort afforded little scope to assess normality. We therefore repeated the contrast after omitting each vehicle well in turn. We report two-sided probabilities without multiplicity correction. The 95% intervals correspond to a nominal two-sided level of 0.05. We used no confirmatory decision threshold.

For each organoid we calculated the 10th, 50th and 90th percentiles of detected nuclear volume on days 0 and 3 and divided each percentile by its baseline value. We repeated this comparison on either side of the median distance to the parent organoid centroid. For axial comparisons, we matched the parent and nuclear labels and individual volumes to records with nuclear *z* coordinates. We split each organoid halfway between its minimum and maximum *z* at each visit. We compared corresponding halves for the day 3 to day 0 percentiles and the day 2 to day 1 nuclear sums (Supplementary Information and Supplementary Table 3).

### Projected area, outer volume and total growth inhibition

From each 3D outer mask, we measured whole-organoid volume *V* and projected area *A* in the XY plane. Mean occupied axial thickness was *V*/*A*. Under isotropic scaling at fixed orientation, volume and area relative to baseline satisfy 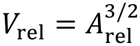. In Fig. 5b,d, we counted organoids with *A*_rel_ > 1 and *V*_rel_ < 1. For Fig. 5c, we divided each organoid’s observed volume fold change by that predicted from its projected area under isotropic scaling. In Fig. 5e, we counted organoids whose outer volume increased and whose nuclear sum decreased from day 0 to day 3. For both the volume ratio and axial thickness, we calculated geometric means within wells and then across equally weighted wells. We back-transformed two-sided 95% *t* intervals for the mean log well value. In the sensitivity analysis, we excluded pairs if the mask cross-section reached half its maximum area within 6 μm of the base at either time point, provided the base did not touch the scan boundary.

For Fig. 5f, we used the same 86 organoids in 34 wells for both readouts. At each concentration, we calculated the geometric mean of individual day 3 fold changes, *F*. For a vehicle fold change *C* > 1, percentage net growth was 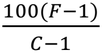 when *F* ≥ 1 and 100(*F* − 1) when *F* < 1. We estimated TGI at the first downward crossing of zero by linear interpolation in log concentration between successive tested positive doses. TGI marks zero net growth from baseline, following the time-zero convention used in anticancer screens [55]. We drew the same wells and organoids for both compartments in 5,000 hierarchical bootstrap samples. The outer-to-nuclear TGI ratio interval uses the 4,873 draws in which both crossings lay within the tested range. The Supplementary Information details how we handled curves without a crossing for the individual intervals.

### Exploratory prediction of endpoint ATP

In the 38 wells with eligible day 2 observations, we used leave-one-well-out linear regression to predict natural log day 3 ATP luminescence after background subtraction. The base model included categorical dose, log baseline tissue load and the outer-volume GR for that well from day 0 to day 2. We added the within-well mean log fold change in summed nuclear volume over the same period. We recalculated the vehicle growth reference using training wells only and compared root mean squared errors across held-out wells (Supplementary Information). We also withheld each of the five plate rows in turn and refitted both models using the remaining rows. To assess how the result depended on knowledge of concentration, we repeated the well-level analysis with concentration omitted from both models.

### Statistics and Reproducibility

The experiment comprised one culture line, one plate and one drug. Each well received one treatment. Wells within a concentration were technical replicates, with organoids nested within wells and repeated measurements within organoids. The complete cohort comprised 67 treated organoids in 29 wells and nine vehicle organoids in four wells. No independent plate was available. Each concentration occupied a single column, so we could not separate concentration effects from column effects. Intervals describe within-plate sampling uncertainty. We selected the nuclear endpoint and the comparisons of observation windows, detection cutoffs, readouts, well weighting, growth rates, morphology and ATP prediction retrospectively. Statistical procedures and sample sizes are given with each analysis. We used Python with NumPy, pandas, SciPy, statsmodels and Matplotlib. We assessed the effects of track selection, regional weighting, curve choice and hypothetical differential detection loss post hoc (Supplementary Tables 11– 14).

OpenAI Codex was used to assist with manuscript editing and code management. The authors take full responsibility for all scientific results reported in this article.

## Supporting information

Supplementary Software

## Author contributions

Sin-Hyoung Hong and HongHoa Hoang contributed equally. S.-H.H. conceived and designed the study, generated the Hoechst reference images and manual annotations for nuclear-segmentation validation, acquired the images used in the figures, analysed organoid trajectories, performed the statistical analyses, interpreted the data and prepared the figures. H.H.H. cultured the organoids, administered doxorubicin, performed holotomographic imaging and carried out the ATP assays. D.R. developed the label-free nuclear-segmentation model. H.L. built the TomoAnalysis segmentation pipeline and performed the segmentation and measurements. J.P., H.M. and S.L. supervised the project and provided resources. Y.P. revised the manuscript.

## Data availability

Supplementary Data 1–3 contain organoid trajectories, fitted responses and resampling results. Supplementary Data 4 contains segmentation benchmarks, imaging cohorts, well-level ATP measurements and selection records. Supplementary Data 5 includes stage coordinates, image identifiers, individual ATP readings and blanks, inputs for the day 1 contrast, compartment volumes for the separate colorectal example in Fig. 1b and sensitivity analyses. The original plate-reader file was not retained. The records do not identify the restored day 3 scans. The exported measurements and source tables are publicly available in the BMOL GitHub repository (version 1.0.0, https://github.com/BMOLKAIST/organoid-drug-sensitivity).

## Code availability

The Python analysis scripts are available in Supplementary Software and in the same GitHub repository (version 1.0.0). The README gives the software requirements and a single command to reproduce the analyses from the exported measurements. The scripts check coordinates and ATP readings, fit paired curves, compare wells and assess predictions. The original segmentation used the Organoid All-in-One workflow in TomoAnalysis 3.0, available under commercial licence from Tomocube Inc. We recorded the workflow name but no checksum for the model weights. Please direct questions about code reuse to the corresponding author.

## Supplementary Information

Supplementary Figs. 1 and 2, Supplementary Tables 1–14, Supplementary Methods, Supplementary Data 1–5 and Supplementary Software accompany this article.

