## Supplementary Information for "Holotomographic estimation of doxorubicin sensitivity from summed nuclear volume in living colorectal cancer organoids"

Correspondence to YongKeun Park (yk.park@kaist.ac.kr).


Supplementary Figures 1 and 2 · Supplementary Tables 1–14 · Supplementary Methods

#### Supplementary Fig. 1. Image selection and growth over successive intervals

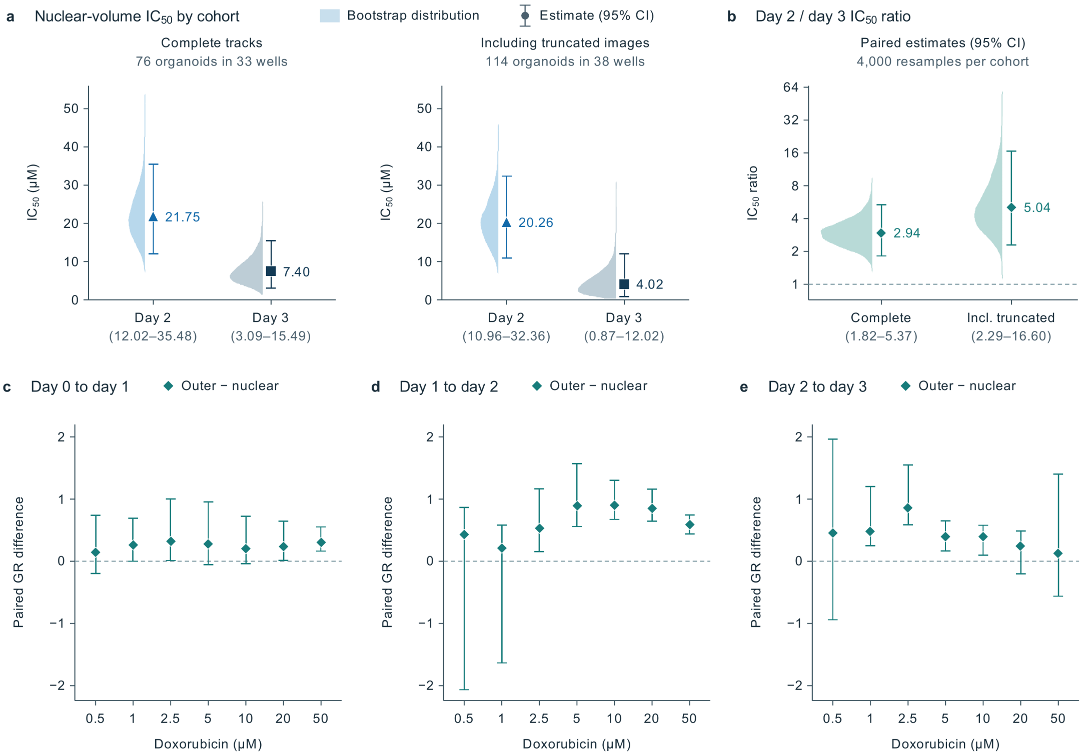



**a,** Nuclear-volume $IC_{50}$ on days 2 and 3 in the complete cohort (76 organoids in 33 wells) and after including partly captured organoids (114 in 38 wells). **b,** Ratio of the day 2 and day 3 estimates with logarithmic scaling. Shading shows the distribution of 4,000 paired bootstrap refits per cohort. The larger cohort includes all complete tracks (Supplementary Table 1).

**c–e,** Outer minus nuclear growth rate inhibition (GR) at seven doxorubicin concentrations. Each interval starts at the preceding scan and uses vehicle growth over the same interval. A positive difference indicates a lower nuclear GR. Symbols and bars in all panels show point estimates and pointwise 95% percentile intervals. The growth comparisons used 10,000 paired hierarchical draws per interval (Supplementary Table 7).

### Supplementary Fig. 2. Day 3 concentration responses in all eligible samples

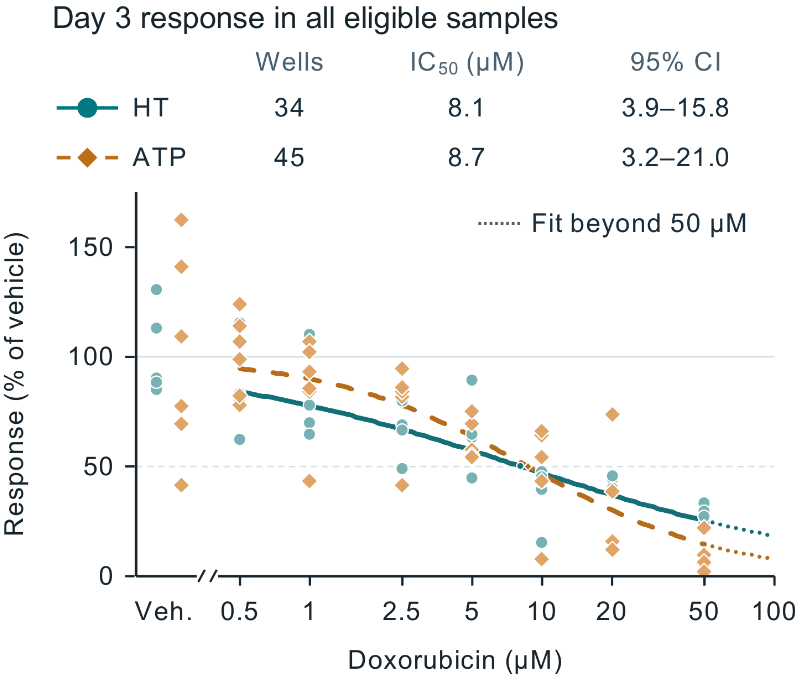


Day 3 responses measured by holotomography (HT) and the endpoint adenosine triphosphate (ATP) assay. The HT fit used the baseline-normalized sums of detected nuclear volume in 86 organoids from 34 wells. Symbols show the geometric mean within each well. The ATP fit used one background-corrected signal per well for 45 wells. Each readout was normalized to its own vehicle group. The horizontal line indicates 50% of the vehicle response. Solid curves cover positive tested concentrations. Dotted extensions above 50 μM are extrapolations.

The fitted half-maximal inhibitory concentration ($IC_{50}$) was 8.14 μM for HT (95% confidence interval [CI], 3.89–15.85 μM) and 8.68 μM for ATP (3.22–20.99 μM). Percentile intervals used 1,000 hierarchical draws for HT and 4,000 well draws for ATP. The fits differ in both sample membership and the unit of analysis. Fig. 2f restricts the comparison to the same 34 wells, with one observation per assay per well.

For the complete four-visit analysis (Fig. 3), nine vehicle and 67 treated organoids in 33 wells met the inclusion criteria. The day 3 estimate for that cohort differs from the estimate above because eligibility depended on all four visits.

### Supplementary Table 1. Cohort membership and daily potency

Each estimate is the concentration that halves the summed detected nuclear-volume response relative to that cohort’s same-day vehicle. Values in parentheses are 95% percentile intervals. Within a fixed cohort, resampling retained the same wells and organoids on both days (4,000 draws).

| Fixed cohort | Organoids / wells | Day 2 $IC_{50}$ (μM) | Day 3 $IC_{50}$ (μM) | Day 2 / day 3 |
| --- | --- | --- | --- | --- |
| Primary, complete tracks | 76 / 33 | 21.75 (12.02–35.48) | 7.40 (3.09–15.49) | 2.94 (1.82–5.37) |
| S7, including truncated images | 114 / 38 | 20.26 (10.96–32.36) | 4.02 (0.87–12.02) | 5.04 (2.29–16.60) |

For the fixed cohort of 76 organoids, the geometric mean day 1 response at 50 μM was 74.5% of vehicle. The fitted curve did not cross 50% within the tested range. The day 1 threshold was therefore recorded as unreached. In the daily eligible sets, the day 2 and day 3 estimates were 22.82 μM (90 organoids, 38 wells) and 8.14 μM (86 organoids, 34 wells). For those day-specific eligible sets, the day 2-to-day 3 ratio was 2.80 (95% CI, 1.78–4.90).

Of the 115 tracks in the selection table, 76 entered the fixed primary cohort and 39 did not. The median baseline outer volume was 2.16 million $μm^3$ for retained organoids and 3.70 million $μm^3$ for those absent. Median baseline axial extent was 157 and 183 μm, respectively. The baseline mask touched an axial acquisition boundary in 3/76 retained and 13/39 absent organoids. Measured axial extent includes the first and last occupied planes.

The extended cohort (S7) included all 76 primary tracks and 38 additional tracks with paired measurements on days 2 and 3. Some volumes were only partly captured (Supplementary Fig. 1a,b). Omitting each plate row in turn gave nuclear day 2 to day 3 ratios of 2.38–3.38 in the primary cohort. Each concentration occupied one column on one plate. The segmentation table contained 479 image records across four visits for 120 positions. Of these, 115 tracks in 39 wells had segmentations at all four visits. Five tracks lacked a complete set of segmentations. One additional vehicle track replaced an empty well only in the day 3 eligible set. Of 115 selected tracks, 114 had positive nuclear measurements for both paired days when partially captured images were allowed. Supplementary Data 4 lists cohort membership.

### Supplementary Table 2. Paired changes in individual wells

For each tracked organoid we divided the day 2 value by its day 1 value. The two fold changes below are geometric means across organoids within a well (Fig. 4c). Wells are numbered within each group in the order shown in Fig. 4c. The last column counts organoids whose outer volume increased and summed detected nuclear volume decreased in the same interval.

| Exposure | Well | Organoids | Outer volume (fold) | Nuclear volume sum (fold) | Both changes |
| --- | --- | ---: | ---: | ---: | ---: |
| Vehicle | 1 | 1 | 1.220 | 1.091 | 0 |
| Vehicle | 2 | 3 | 1.558 | 1.248 | 0 |
| Vehicle | 3 | 3 | 1.212 | 1.059 | 2 |
| Vehicle | 4 | 2 | 1.407 | 1.206 | 0 |
| 5 μM | 1 | 1 | 1.280 | 1.106 | 0 |
| 5 μM | 2 | 3 | 1.184 | 0.873 | 3 |
| 5 μM | 3 | 3 | 1.193 | 0.897 | 2 |
| 5 μM | 4 | 3 | 1.022 | 0.718 | 2 |
| 10 μM | 1 | 2 | 1.073 | 0.785 | 2 |
| 10 μM | 2 | 2 | 1.075 | 0.674 | 1 |
| 10 μM | 3 | 2 | 1.156 | 0.879 | 2 |
| 10 μM | 4 | 2 | 1.078 | 0.665 | 2 |
| 10 μM | 5 | 3 | 0.921 | 0.639 | 1 |

At 5 μM, seven of ten organoids and three of four wells met both criteria. At 10 μM, eight of 11 organoids showed both changes, compared with two of nine vehicle organoids. Both vehicle organoids were in the same well. The median outer and nuclear fold changes were 1.05 and 0.74 at 10 μM and 1.38 and 1.14 in vehicle. Four of five wells at this dose and zero of four vehicle wells met the directional criterion. Requiring an outer increase and nuclear decrease each greater than 5% retained four of the five wells in this dose group. Requiring changes greater than 10% retained one of these five wells. Neither threshold was met by any vehicle well. These thresholds test sensitivity to the magnitude of change.

In the same 11 organoids initially treated with 10 μM, none showed both changes between days 0 and 1, eight did between days 1 and 2, and one did between days 2 and 3. Ten showed both changes between baseline and day 3. At an initial 2.5 μM, both changes occurred in three of nine organoids (two of four wells) between days 1 and 2 and eight of nine organoids (four of four wells) between days 2 and 3 (Supplementary Table 4).

#### Supplementary Table 3. Nuclear-volume changes by axial position

We matched nuclear and parent labels and instance volumes to the original segmentation exports for all 20 organoids on days 1 and 2. The 40 acquisitions contained 26,759 nuclear observations. At each visit, we split each parent mask at the midpoint of its minimum and maximum axial coordinates and summed the detected nuclear volumes in each half. The denominator is the number of paired organoids in the group.

| Region assessed | Vehicle, sum decreased | 10 μM, sum decreased |
| --- | ---: | ---: |
| Whole organoid | 2/9 | 11/11 |
| Lower half | 0/9 | 11/11 |
| Upper half | 7/9 | 10/11 |
| Both halves in the same organoid | 0/9 | 10/11 |

The upper half alone showed a decline in seven of nine vehicle organoids. None of these had a simultaneous decline in the lower half. At 10 μM, the sum fell in both halves in ten of 11 organoids, spanning all five treated wells. The two halves are defined relative to each organoid at each visit. Changes in tissue shape, nuclear position and depth-dependent detection can all influence regional sums.

Here we compare regional sums for two groups between days 1 and 2. Supplementary Table 12 uses each organoid’s day 0 scan as the reference across all concentrations. The size percentiles in Supplementary Methods describe individual detections. We tracked organoids and segmented the nuclei anew at each visit. We lacked independent 3D reference boundaries for the drug plate.

### Supplementary Table 4. Outer and nuclear volume changes across doses and intervals

The 76 organoids in 33 wells were measured at four visits. Medians summarize organoid fold changes over each successive interval. The last two columns count organoids and wells with an increase in outer volume and a decrease in summed nuclear volume. We used geometric means within wells. Fig. 4b and Supplementary Table 6 compare the middle interval with the full observation window.

| Days | Initial dose (μM) | Median outer fold | Median nuclear fold | Organoids with both changes | Wells with both changes |
| --- | --- | ---: | ---: | ---: | ---: |
| 0–1 | Vehicle | 1.408 | 1.421 | 0/9 | 0/4 |
| 0–1 | 0.5 | 1.328 | 1.360 | 1/9 | 0/4 |
| 0–1 | 1 | 1.335 | 1.271 | 1/8 | 0/4 |
| 0–1 | 2.5 | 1.380 | 1.435 | 0/9 | 0/4 |
| 0–1 | 5 | 1.529 | 1.422 | 0/10 | 0/4 |
| 0–1 | 10 | 1.349 | 1.381 | 0/11 | 0/5 |
| 0–1 | 20 | 1.380 | 1.298 | 2/11 | 0/4 |
| 0–1 | 50 | 1.184 | 1.085 | 3/9 | 1/4 |
| 1–2 | Vehicle | 1.379 | 1.140 | 2/9 | 0/4 |
| 1–2 | 0.5 | 1.298 | 1.132 | 4/9 | 2/4 |
| 1–2 | 1 | 1.262 | 1.047 | 2/8 | 1/4 |
| 1–2 | 2.5 | 1.241 | 1.023 | 3/9 | 2/4 |
| 1–2 | 5 | 1.176 | 0.866 | 7/10 | 3/4 |
| 1–2 | 10 | 1.052 | 0.737 | 8/11 | 4/5 |
| 1–2 | 20 | 0.972 | 0.710 | 5/11 | 2/4 |
| 1–2 | 50 | 0.817 | 0.545 | 1/9 | 1/4 |
| 2–3 | Vehicle | 1.160 | 1.112 | 1/9 | 0/4 |
| 2–3 | 0.5 | 1.076 | 1.051 | 2/9 | 1/4 |
| 2–3 | 1 | 1.055 | 0.956 | 4/8 | 3/4 |
| 2–3 | 2.5 | 1.055 | 0.886 | 8/9 | 4/4 |
| 2–3 | 5 | 0.935 | 0.820 | 0/10 | 0/4 |
| 2–3 | 10 | 0.902 | 0.778 | 1/11 | 0/5 |
| 2–3 | 20 | 0.895 | 0.839 | 1/11 | 0/4 |
| 2–3 | 50 | 0.885 | 0.860 | 4/9 | 1/4 |

### Supplementary Table 5. Matched estimates of drug sensitivity

We used the same 76 organoids in 33 wells on days 1–3, including nine vehicle organoids in four wells. Each response was normalized to the same-day vehicle value of its own compartment. NR indicates that the fitted curve did not reach 50% of vehicle between 0.5 and 50 μM.

| Readout | Day | $IC_{50}$ (μM) | 95% CI (μM) | In range / 4,000 |
| --- | --- | --- | --- | --- |
| Nuclear sum | 1 | NR | — | 0 |
| Nuclear sum | 2 | 21.75 | 12.02–35.48 | 3,999 |
| Nuclear sum | 3 | 7.40 | 3.09–15.49 | 4,000 |
| Outer volume | 1 | NR | — | 0 |
| Outer volume | 2 | NR | — | 1,271 |
| Outer volume | 3 | 25.01 | 8.32–56.23 | 3,808 |

The final column counts bootstrap fits with a midpoint in the tested range. Intervals include all draws, even when a fitted midpoint exceeded the highest concentration. The paired nuclear day 2 to day 3 ratio was 2.94 (95% CI, 1.82–5.37). On day 3, the outer to nuclear ratio was 3.38 (95% CI, 2.09–6.03). Restricting the interval calculation to the 3,808 draws in which both midpoints fell within range gave 2.09–5.75.

### Sensitivity to individual rows and wells

| Row omitted | Outer, day 2 | Outer, day 3 | Nuclear, day 3 | Day 3 ratio |
| --- | --- | --- | --- | --- |
| None | NR | 25.01 | 7.40 | 3.38 |
| B | NR | 25.70 | 5.87 | 4.38 |
| C | NR | 21.14 | 7.42 | 2.85 |
| D | NR | 36.87 | 10.75 | 3.43 |
| E | 44.78 | 16.66 | 5.27 | 3.16 |
| F | 49.60 | 28.58 | 8.52 | 3.35 |

The three concentration columns give $IC_{50}$ values in μM. The ratio divides the outer estimate by the nuclear estimate. Omitting row E or F moved the day 2 outer midpoint into the tested range. Across 33 single-well omissions, the day 3 ratio ranged from 3.12 to 3.88. Each dose occupied one column on a single plate, so dose and column effects cannot be separated.

#### Supplementary Table 6. Changes seen only at intermediate scans

We classified each organoid in two windows. In each window we required outer volume to rise and summed nuclear volume to fall. The four categories are mutually exclusive. The two columns marked ‘only’ count changes confined to one window. Vehicle is listed separately.

| Dose (μM) | Total | Day 1–2 only | Both | Day 0–3 only | Neither |
|---|---|---|---|---|---|
| Vehicle | 9 | 2 | 0 | 0 | 7 |
| 0.5 | 9 | 3 | 1 | 0 | 5 |
| 1 | 8 | 2 | 0 | 1 | 5 |
| 2.5 | 9 | 1 | 2 | 1 | 5 |
| 5 | 10 | 4 | 3 | 0 | 3 |
| 10 | 11 | 0 | 8 | 2 | 1 |
| 20 | 11 | 1 | 4 | 4 | 2 |
| 50 | 9 | 1 | 0 | 1 | 7 |
| All treated | 67 | 12 | 18 | 9 | 28 |

#### Effect of the minimum change in each readout

The first table uses direction alone. The rows below impose a minimum magnitude on both changes within each window, pooling the seven treated doses. For wells, we applied the same rules to the geometric mean fold changes of the two readouts.

| Unit | Cutoff | Total | Day 1–2 only | Both | Day 0–3 only | Neither |
|---|---|---|---|---|---|---|
| Organoid | 0% | 67 | 12 | 18 | 9 | 28 |
| Organoid | 5% | 67 | 8 | 9 | 10 | 40 |
| Organoid | 10% | 67 | 5 | 3 | 11 | 48 |
| Well | 0% | 29 | 7 | 8 | 3 | 11 |
| Well | 5% | 29 | 2 | 5 | 5 | 17 |
| Well | 10% | 29 | 2 | 1 | 7 | 19 |

At a 5% cutoff, outer volume had to rise by more than 5% and the nuclear sum had to fall by more than 5%. Neither of the two vehicle organoids showing both changes between days 1 and 2 passed this cutoff. No vehicle well met both directional criteria in either window. The windows differ in duration and share the same organoids.

### Supplementary Table 7. Volume-based growth rate inhibition across doses

For each readout we compared growth at the indicated dose with growth in vehicle over the same interval. Each entry is an estimate with a pointwise 95% bootstrap interval in parentheses. Differences were calculated within draws as outer GR minus nuclear GR.

#### Baseline to day 2 (Fig. 4g)

| Dose ($\mu$M) | Outer GR | Nuclear GR | Difference |
| --- | --- | --- | --- |
| 0.5 | 0.91 (0.41, 2.12) | 0.68 (0.20, 1.49) | 0.23 (−0.02, 0.75) |
| 1 | 0.71 (0.39, 1.51) | 0.52 (0.18, 1.26) | 0.19 (−0.07, 0.51) |
| 2.5 | 0.88 (0.46, 1.83) | 0.57 (0.17, 1.20) | 0.31 (0.10, 0.78) |
| 5 | 0.79 (0.44, 1.61) | 0.31 (−0.07, 0.99) | 0.48 (0.17, 0.96) |
| 10 | 0.49 (0.23, 1.03) | −0.07 (−0.26, 0.11) | 0.56 (0.38, 1.02) |
| 20 | 0.35 (0.09, 0.75) | −0.23 (−0.50, −0.02) | 0.57 (0.37, 0.94) |
| 50 | −0.03 (−0.14, 0.17) | −0.56 (−0.72, −0.39) | 0.53 (0.39, 0.73) |

#### Paired differences over successive intervals (Supplementary Fig. 1c–e)

| Dose ($\mu$M) | Day 0 to 1 | Day 1 to 2 | Day 2 to 3 |
| --- | --- | --- | --- |
| 0.5 | 0.14 (−0.20, 0.74) | 0.43 (−2.07, 0.87) | 0.46 (−0.94, 1.96) |
| 1 | 0.26 (0.000019, 0.69) | 0.21 (−1.63, 0.58) | 0.48 (0.25, 1.20) |
| 2.5 | 0.32 (0.01, 1.00) | 0.53 (0.15, 1.16) | 0.86 (0.59, 1.55) |
| 5 | 0.28 (−0.05, 0.96) | 0.90 (0.56, 1.57) | 0.40 (0.17, 0.65) |
| 10 | 0.20 (−0.04, 0.72) | 0.90 (0.67, 1.30) | 0.40 (0.10, 0.58) |
| 20 | 0.24 (0.02, 0.64) | 0.85 (0.64, 1.16) | 0.25 (−0.20, 0.49) |
| 50 | 0.31 (0.16, 0.55) | 0.59 (0.44, 0.75) | 0.13 (−0.56, 1.40) |

Each comparison used 10,000 hierarchical draws. Both vehicle readouts grew in all draws for days 0–2 and 0–1, in 9,990 draws for days 1–2 and in 9,994 draws for days 2–3. We used these draws for the paired differences. Intervals are descriptive and unadjusted for multiple comparisons. Supplementary Data 2 includes the individual GR estimates and the number of valid draws.

#### Supplementary Table 8. Sensitivity of day 3 nuclear $IC_{50}$ to image selection

These day 3 estimates use all eligible pairs for each selection rule, independently of eligibility on the intervening days. Counts in the table refer to treated organoids and wells. The first row uses 86 organoids in 34 wells when vehicle is included. RI denotes refractive index. Intervals are 95% percentile confidence intervals.

| Analysis set | Organoids | Wells | $IC_{50}$ (μM) | 95% CI (μM) |
| --- | ---: | ---: | ---: | ---: |
| Primary analysis | 74 | 29 | 8.14 | 3.89–15.85 |
| S7 · Include truncated organoids | 99 | 33 | 4.02 | 0.94–11.48 |
| S1 · Tracking distance ≤30 μm | 71 | 29 | 8.84 | 3.72–17.78 |
| S2 · Exclude flagged masks | 61 | 29 | 8.66 | 3.54–16.98 |
| S3 · Restrict to plate rows B–F | 74 | 29 | 8.14 | 3.67–16.60 |
| S4 · Exclude plate row E | 66 | 26 | 6.93 | 3.35–15.68 |
| S5 · Omit replacement vehicle track | 74 | 29 | 7.58 | 3.31–15.14 |
| S6 · Include all analysed pairs | 99 | 33 | 4.36 | 1.12–11.75 |

The first row gives the daily eligible analysis in Supplementary Fig. 2. S1–S7 label alternative image selections. For each organoid we divided the day 3 nuclear sum by its baseline sum and normalized this fold change to the vehicle geometric mean. We sampled wells within concentrations and organoids within wells, recalculating vehicle references for each draw. The first row uses 1,000 draws and the alternatives use 500 draws. S6 includes pairs beyond the primary selection. S7 permits partially captured volumes. The fixed-cohort comparisons in Fig. 3c–e and Supplementary Fig. 1a,b instead used 4,000 paired draws.

The daily reference analysis and S5 both retained low-contrast images and the same 74 treated organoids. S5 omitted one replacement vehicle track, leaving 11 vehicle organoids instead of 12. This change in the reference group accounts for the difference between the point estimates.

### Supplementary Table 9. Detection size, axial position and tracking quality

We kept the 76 organoids in 33 wells fixed. At each visit, we excluded detections below the indicated volume and recalculated each organoid’s baseline and the corresponding vehicle reference. The outer-volume fit was unchanged. The last two columns compare the fitted midpoints. Values are point estimates from the same plate.

| Minimum ($\mu m^3$) | Nuclear day 2 $IC_{50}$ (μM) | Nuclear day 3 $IC_{50}$ (μM) | Nuclear day 2 / day 3 | Day 3 outer / nuclear |
| --- | --- | --- | --- | --- |
| All | 21.75 | 7.40 | 2.940 | 3.381 |
| 100 | 21.36 | 7.23 | 2.953 | 3.457 |
| 200 | 20.63 | 6.91 | 2.985 | 3.619 |
| 300 | 20.22 | 6.71 | 3.015 | 3.729 |

#### Effect of additional image and tracking checks

All 11 organoids at 10 μM showed a decline in summed nuclear volume between days 1 and 2 at every size cutoff. The comparisons below use the unfiltered sum. The last column counts organoids that both increased in outer volume and decreased in nuclear sum.

| Group | Selection | Organoids | Wells | Nuclear sum fell | Both changes |
| --- | --- | --- | --- | --- | --- |
| Vehicle | Complete | 9 | 4 | 2 | 2 |
| Vehicle | All checks | 8 | 4 | 2 | 2 |
| 10 μM | Complete | 11 | 5 | 11 | 8 |
| 10 μM | All checks | 6 | 4 | 6 | 4 |

We required one parent assignment and no contact with either axial boundary at both visits, no segmentation flag for either baseline–visit pair and a recorded lateral distance of at most 30 μm from baseline at both visits. The segmentation flag marked a cell-layer fraction below 0.8, a fraction of nuclei outside the organoid of at least 0.5 or solidity below 0.4. Among treated organoids, four touched an axial boundary, one of these also carried a segmentation flag and a fifth lacked an automated distance entry. Both axial sums fell in 10 of 11 treated organoids and 0 of 9 vehicle organoids before these restrictions (Fig. 2e and Supplementary Table 3).

#### Checks against acquisition coordinates

All 228 follow-ups matched the nearest day 0 position in the same well. Of 76 scans per day, 76, 75 and 73 were within 30 μm of baseline on days 1, 2 and 3, respectively. Two automated distances were blank for E8_T02, whose day 2 and day 3 images had both been flagged for proximity to another field. The recalculated distance was 9.06 μm on both days. We retained the original flags.

| Tracks | Day 2 / day 3 | Outer / nuclear | Lower in | Response ratio | Wells |
| --- | --- | --- | --- | --- | --- |
| All 76 | 2.94 | 3.38 | 26/29 | 0.737 | 33 |
| Omit E8_T02 (75) | 2.77 | 3.28 | 26/29 | 0.736 | 33 |
| Filtered (72) | 2.84 | 3.62 | 27/29 | 0.714 | 33 |

The first two ratios compare $IC_{50}$ values for the nuclear sum across days and for outer versus nuclear volume on day 3. The fourth column counts treated wells with a lower nuclear response. The response ratio gives each dose equal weight (nuclear/outer). The filter required three recorded distances of at most 30 μm and no proximity flag. All sets include four vehicle wells.

After omitting E8_T02, nuclear $IC_{50}$ estimates were 21.40 and 7.72 μM on days 2 and 3. The day 3 outer estimate was 25.32 μM. Eight wells spanned the 50% reference, including four of five at 10 μM. For the 72 retained organoids, the respective estimates were 22.84, 8.03 and 29.08 μM.

### Supplementary Table 10. Paired well responses and sensitivity to the vehicle reference

Responses on day 3 are percentages of the corresponding vehicle fold change. Each organoid contributed a ratio to baseline. We calculated geometric means within each well and then across wells. Four vehicle wells set each reference. Mean size is summed nuclear volume divided by the number of detections before normalization. Multiplying the count and size percentages and dividing by 100 therefore gives the nuclear percentage apart from rounding.

| Dose (μM) | Wells | Count (%) | Mean size (%) | Nuclear (%) | Outer (%) | Nuclear lower | Across 50% |
|---|---|---|---|---|---|---|---|
| 0.5 | 4 | 80.1 | 104.1 | 83.3 | 95.3 | 2 | 0 |
| 1 | 4 | 76.2 | 100.5 | 76.6 | 84.7 | 3 | 0 |
| 2.5 | 4 | 67.0 | 95.6 | 64.0 | 86.6 | 4 | 0 |
| 5 | 4 | 73.0 | 82.7 | 60.4 | 79.7 | 4 | 1 |
| 10 | 5 | 48.2 | 69.9 | 33.7 | 60.5 | 5 | 5 |
| 20 | 4 | 53.4 | 74.8 | 39.9 | 56.5 | 4 | 3 |
| 50 | 4 | 49.3 | 57.2 | 28.2 | 41.6 | 4 | 0 |

The last two columns count wells with a lower nuclear than outer response and wells with a nuclear response below 50% and outer response above 50%, respectively. At reference levels of 45%, 50% and 55%, the respective counts were 11, 9 and 7 of 29 wells overall and 4, 5 and 3 of 5 wells at 10 μM. These are descriptive comparisons of two normalized responses.

#### Omitting one vehicle well at a time

| Vehicle omitted | Nuclear lower | Across 50% | Across 50% at 10 μM |
|---|---|---|---|
| None | 26/29 | 9/29 | 5/5 |
| B3 | 26/29 | 7/29 | 3/5 |
| D3 | 27/29 | 12/29 | 5/5 |
| E3 | 26/29 | 7/29 | 3/5 |
| F3 | 27/29 | 10/29 | 5/5 |

#### Sensitivity of fitted concentrations to the unit of analysis

| Unit | Nuclear day 2 $IC_{50}$ (μM) | Nuclear day 3 $IC_{50}$ (μM) | Outer day 3 $IC_{50}$ (μM) | Day 2 / day 3 | Outer / nuclear |
|---|---|---|---|---|---|
| Organoid | 21.75 | 7.40 | 25.01 | 2.94 | 3.38 |
| Well | 23.66 | 7.71 | 27.89 | 3.07 | 3.62 |

The same curve model was fitted to 67 treated organoids or to 29 treated wells after the corresponding vehicle normalization. In both fits, the day 2 outer curve did not reach half the vehicle response in the tested range. Ratios use unrounded estimates. Only the organoid-weighted comparisons carry the intervals reported in Fig. 3e. Supplementary Data 4 lists the individual wells and all reference checks.

### Supplementary Table 11. Image sharpness and track selection

#### a. Local detection in one manually annotated organoid

| Group | Patches | Sharpness | Reference | Predicted | Matched | Recall | $F_1$ |
| --- | --- | --- | --- | --- | --- | --- | --- |
| Low | 10 | 13.94–27.31 | 166 | 25 | 21 | 0.127 | 0.220 |
| Middle | 9 | 29.10–39.97 | 130 | 47 | 44 | 0.338 | 0.497 |
| High | 10 | 40.38–71.66 | 210 | 115 | 104 | 0.495 | 0.640 |

We matched centroids within 5 μm and pooled counts across the patches in each group. Recall is the matched fraction of reference nuclei. Detection $F_1$ is twice the number of matches divided by the sum of reference and predicted counts. The patch analysis uses selected regions. The full five-plane benchmark in Fig. 2d includes 525 reference nuclei.

The ranges are the observed minima and maxima of the mean Laplacian variance. The individual scores in Fig. 2d have group labels but lack paired continuous sharpness values. Group totals allow a pooled comparison. Neither the patch counts nor the detection scores for 14 development volumes quantify the error in summed nuclear volume on the drug plate.

#### b. Initial doxorubicin concentrations at 50% of vehicle

| Cohort | Tracks | Wells (vehicle) | $N_2$ | $N_3$ | $O_3$ | $N_2/N_3$ | $O_3/N_3$ |
| --- | --- | --- | --- | --- | --- | --- | --- |
| Main | 76 | 33 (4) | 21.75 | 7.40 | 25.01 | 2.94 | 3.38 |
| Strict | 42 | 26 (3) | 23.81 | 8.17 | 31.17 | 2.91 | 3.81 |
| Broad | 114 | 38 (5) | 20.26 | 4.02 | 22.73 | 5.04 | 5.66 |
| Days 0 and 3 checked | 57 | 30 (3) | — | 8.84 | 30.81 | — | 3.49 |
| Day 3 eligible | 86 | 34 (5) | — | 8.14 | 24.71 | — | 3.04 |

$N_2$ and $N_3$ denote the nuclear $IC_{50}$ on days 2 and 3. $O_3$ denotes the outer-volume $IC_{50}$ on day 3. Concentrations are in μM. Ratios use unrounded values. Dashes mark comparisons outside the scope of the day 3 analyses. The fits give each organoid equal weight and use a separate vehicle reference for each cohort, day and readout.

The main cohort includes all 76 complete tracks. For the strict cohort we applied the four checks in Supplementary Table 9 to all six visit pairs. The day 0 and 3 check applies the same criteria only to that pair. The broader cohort allows truncated acquisitions with measurable nuclear sums on days 0, 2 and 3. Day 3 eligibility requires an eligible baseline and day 3 measurement. The cohorts overlap and come from one plate.

### Supplementary Table 12. Axial coverage and nuclear-volume recovery

#### a. Nuclear $IC_{50}$ in each axial half and in the whole organoid

| Coverage | Tracks / wells | Region | Day 2 (μM) | Day 3 (μM) | Day 2 / day 3 |
| --- | --- | --- | --- | --- | --- |
| Through day 2 | 76 / 33 | Lower | 15.97 | — | — |
| Through day 2 | 76 / 33 | Upper | 42.71 | — | — |
| Through day 2 | 76 / 33 | Whole | 21.75 | — | — |
| All visits | 48 / 28 | Lower | 15.00 | 5.57 | 2.69 |
| All visits | 48 / 28 | Upper | NR | 42.90 | NR |
| All visits | 48 / 28 | Whole | 23.49 | 9.91 | 2.37 |

Each region uses its own baseline and same-day vehicle reference. We split each organoid at its axial midpoint at each visit. Dashes indicate unavailable measurements for the full cohort on day 3. NR means the curve did not reach 50% of vehicle within 0.5–50 μM. The 48 tracks form a subset of the 76.

#### b. Day 3 fold changes from baseline before vehicle normalization

| Treatment | Tracks | Wells | Lower half | Upper half | Whole |
| --- | --- | --- | --- | --- | --- |
| Vehicle | 6 | 4 | 2.124 | 1.281 | 1.799 |
| 50 μM | 5 | 3 | 0.504 | 0.505 | 0.526 |

Values are geometric means across organoids. Vehicle growth varied by region. At 50 μM the two halves had similar fold changes. To vary the contribution of the upper half, we multiplied its sum by 0.5, 1 or 2 at every visit before adding the lower sum. The corresponding day 2 to day 3 $IC_{50}$ ratios were 2.55, 2.37 and 2.12 in the 48 tracks.

#### c. Hypothetical loss of detected volume in treated organoids on day 3

| Assumed recovery | $N_3$ (μM) | $N_2/N_3$ | $O_3/N_3$ | Wells with lower nuclear response |
| --- | --- | --- | --- | --- |
| 100% | 7.40 | 2.94 | 3.38 | 26 of 29 |
| 90% | 10.88 | 2.00 | 2.30 | 26 of 29 |
| 80% | 15.79 | 1.38 | 1.58 | 21 of 29 |
| 70% | 22.92 | 0.95 | 1.09 | 10 of 29 |
| 60% | 34.23 | 0.64 | 0.73 | 3 of 29 |

We divided each treated day 3 nuclear sum in the main cohort by the stated fraction and refitted the curves. Vehicle, baseline, day 2 and outer volumes were unchanged. Symbols follow Supplementary Table 11. The fractions are hypothetical and probe an error that varies by treatment and time. We did not measure recovery or infer it from detection $F_1$.

### Supplementary Table 13. Curve choice and paired responses in the same wells

#### a. Concentration at 50% of the corresponding vehicle response

| Method | $N_2$ (μM) | $N_3$ (μM) | $O_3$ (μM) | $N_2/N_3$ | $O_3/N_3$ |
| --- | --- | --- | --- | --- | --- |
| Fixed limits | 21.75 | 7.40 | 25.01 | 2.94 | 3.38 |
| Free lower limit | 21.75 | 6.44 | 23.64 | 3.37 | 3.67 |
| Interpolation | 21.19 | 5.92 | 26.60 | 3.58 | 4.49 |
| Omit 50 μM | NR | 7.09 | NR | NR | NR |

$N_2$, $N_3$ and $O_3$ are defined in Supplementary Table 11. We used 76 organoids in 33 wells and fixed the upper limit at 100%. We set the lower limit to zero or estimated it between 0% and 99%, solving for the concentration at 50% of vehicle in each case. We also interpolated linearly between adjacent geometric means on the log concentration axis.

Omitting 50 μM left 67 organoids in 29 wells. NR indicates no crossing in the remaining 0.5–20 μM range. The full-range outer-volume interval on day 3 extended beyond 50 μM. We kept out-of-range bootstrap estimates when calculating intervals.

#### b. Paired day 3 responses without a curve fit

| Cohort | Lower nuclear, all doses | Across 50%, all doses | Lower nuclear, 10 μM | Across 50%, 10 μM |
| --- | --- | --- | --- | --- |
| Main | 26 / 29 | 9 / 29 | 5 / 5 | 5 / 5 |
| Strict | 23 / 23 | 9 / 23 | 4 / 4 | 3 / 4 |
| Broad | 31 / 33 | 11 / 33 | 5 / 5 | 1 / 5 |
| Days 0 and 3 checked | 26 / 27 | 11 / 27 | 5 / 5 | 5 / 5 |
| Day 3 eligible | 27 / 29 | 10 / 29 | 5 / 5 | 5 / 5 |

Entries count treated wells. We compared the two baseline fold changes after normalization to their respective vehicle wells. The more restrictive criterion requires the nuclear response below 50% and the outer response above 50%. At 10 μM, changing only the treated set or only the vehicle set from main to broad left four of five wells across 50%. Changing both left one.

#### c. Geometric mean ratios of normalized responses across seven doses

| Cohort | Nuclear, day 3 / day 2 | Day 3, nuclear / outer |
| --- | --- | --- |
| Main | 0.772 (0.708–0.832) | 0.737 (0.660–0.819) |
| Strict | 0.764 (0.687–0.841) | 0.697 (0.606–0.815) |

Each concentration contributed equally after averaging log ratios across wells within dose. Parentheses give within-plate 95% percentile intervals from 20,000 resamples of intact wells within concentration, including vehicle. Panel c compares responses. Panel a compares the concentrations needed to reach the response criterion.

### Supplementary Table 14. ATP measurements and prediction from day 2

#### a. Association of nuclear volume and ATP within concentration groups

| Group | Wells | Scale | Pooled | Within dose | Within dose, omit one well |
| --- | --- | --- | --- | --- | --- |
| All wells | 34 | Log | 0.745 | 0.346 | −0.051 to 0.399 |
| All wells | 34 | Linear | 0.660 | −0.008 | −0.119 to 0.087 |
| Treated only | 29 | Log | 0.757 | 0.422 | 0.010 to 0.492 |
| Treated only | 29 | Linear | 0.728 | 0.194 | 0.045 to 0.273 |

Fig. 2f includes 86 eligible organoids in 34 wells, of which five were vehicle controls. HT measures the geometric mean nuclear-volume fold change of imaged organoids in a well. The ATP assay records the whole well’s background-corrected luminescence. We calculated Pearson correlations on both scales before and after subtracting the mean of each readout within each concentration. For log correlations we transformed both measurements before centring.

We omitted each well in turn, recalculated concentration means and correlated the residuals. Omitting E8 gave the lowest within-dose correlation on the log scale for the 34-well analysis. Two eligible organoids contributed to this well. One lacked two automated distance entries (Supplementary Table 9). We kept the well in the main analysis. These checks assess the influence of individual wells on the association.

#### b. Day 3 ATP prediction with known concentration

| Held out | Folds | Base RMSE | RMSE with nuclear sum | Wells with smaller error |
| --- | --- | --- | --- | --- |
| One well | 38 | 0.666 | 0.697 | 18 / 38 |
| One row | 5 | 0.672 | 0.755 | 15 / 38 |

This analysis uses 38 wells with day 2 imaging and day 3 ATP. The base model includes categorical concentration, log baseline tissue load and outer-volume growth rate corrected for vehicle growth. We added the mean log fold change in nuclear volume from day 0 to day 2 in each well. Each training set supplied its own vehicle growth reference.

Each well contributed one held-out prediction per model under each scheme. RMSE is the root mean squared error of log ATP across all 38 predictions. The final column counts individual wells with a smaller absolute error after adding the nuclear measurement. Withholding one row at a time tests sensitivity to plate position within this experiment. Concentration remained confounded with column.

With concentration in the model, adding the nuclear measurement increased the error under both schemes. The association in panel a uses day 3 imaging from 34 wells. The prediction in panel b uses day 2 imaging from 38 wells. For the model without concentration, see “Prediction of day 3 ATP in held-out wells” in Supplementary Methods.

#### c. Source of the ATP measurements

The stored image of the plate-reader spreadsheet contained two readings from each of 54 wells. The analysis used 45 sample wells and five blanks per reading. Four reagent-only wells were excluded. We verified all 108 transcribed values against the image. Mean blank signals were −711.8 and 2,600.7 relative light units on the first and second readings, respectively. We retained negative values when calculating the background. Subtraction of the corresponding mean reproduced all 90 corrected values in Supplementary Data 4. Supplementary Data 5 gives the 100 readings used in this calculation.

### Supplementary Methods

#### Nuclear segmentation and detection benchmarks

We compared three procedures on development datasets (Fig. 2). The direct 2D model used the central refractive index (RI) plane. The direct 2.5D model added the immediately adjacent axial planes. The two-stage comparator first predicted a 3D nuclear fluorescence image from RI, then segmented instances from that image. The drug-response analysis used direct 2.5D inference.

A fine-tuned Segment Anything for Microscopy model produced training and reference masks from measured Hoechst images. The direct RI network used a base Vision Transformer encoder and a UNETR decoder to predict foreground, centre-distance and boundary-distance maps. We applied a 2D watershed transform in each plane and linked instances along the axial dimension. The development implementation in Fig. 2a downsampled the lateral dimensions twofold, scaled each volume between its $1^{st}$ and $99^{th}$ intensity percentiles to an 8-bit range and used 1,024-pixel patches with a 256-pixel overlap.

We matched predicted instances to Hoechst-derived masks in 14 development volumes by 3D intersection over union. For the direct 2.5D model used on the drug plate, pooled $F_1$ was 0.422 at a threshold of 0.3 and 0.188 at 0.5. In a separate dense colorectal cancer organoid, 525 manually annotated nuclei occupied five consecutive planes. We restricted both sets of instances to these planes and matched their centroids one to one by Hungarian assignment within 5 μm. Pooled $F_1$ was 0.499 for the direct 2.5D model and 0.758 for the two-stage comparator. In each benchmark, pooled $F_1$ was twice the number of matches divided by the sum of the predicted and reference instance counts.

For Fig. 2d we used 29 patches from the manually annotated specimen. Each patch spanned $50 \times 50$ μm ($227 \times 227$ pixels) over five planes and contained at least 20 reference nuclear cross-sections. We multiplied RI values by 10,000, computed the variance of the response to a $3 \times 3$ Laplacian in each plane and averaged the five variances. We ranked patches by sharpness and pooled detection counts within three groups (Supplementary Table 11).

#### Verification of the drug-plate nuclear measurements

For the day 0 and day 3 nuclear-size comparison, 31 acquisitions supplied masks from the original analysis and nine from reanalysis with the same designated single-stage 2.5D model. The reanalysis recorded the weights file. The original workflow identified the model but did not retain a file hash for independent comparison. Across 40 baseline and day 3 acquisitions, 25,060 detected nuclear instances were matched to their parent tissues. Recomputing counts, summed volume and three volume percentiles reproduced the reported values for all 20 organoids at both visits. For each percentile, we divided the day 3 value by that organoid’s baseline value, then took the median ratio within each well. The nine reanalysed acquisitions used the 890-nm direct 2.5D model, with scale 0.5 and batch size 4.

#### Treatment timing and image selection

Time zero denotes the first addition of doxorubicin or vehicle. Day 0 measurements refer to each organoid’s first scan. The experimental schedule records a medium change after imaging on day 1. The corresponding author recalls that the replacement medium in the treated wells contained doxorubicin. The schedule does not specify the drug concentration after the exchange. All dose labels refer to the initial concentrations.

The segmentation table covered 120 positions in 40 wells across four visits. Of 479 images, 357 were intact, 54 were flagged for review and 68 were marked for exclusion. A review flag alone did not exclude an image. Nuclear analyses included 100, 90 and 86 organoids on days 1, 2 and 3, respectively. All 76 organoids with paired nuclear measurements on days 2 and 3 also had day 1 measurements (Fig. 3 and Supplementary Table 1).

On day 3, 87 organoids in 35 wells had eligible outer volumes. One vehicle organoid lacked paired area measurements. One organoid at 50 μM lacked a paired nuclear measurement. We excluded both from Fig. 5b,c, leaving 85 organoids in 33 wells with all three measurements, including ten in four wells at the highest dose. Fig. 5f also included the vehicle organoid (86 organoids in 34 wells). Nine organoids in four wells at the highest dose qualified for the four-day geometry analysis.

Allowing truncated acquisitions increased the treated sample from 74 organoids in 29 wells to 99 in 33 wells and lowered the day 3 nuclear-volume $IC_{50}$ to 4.02 μM. The daily eligible analysis and the row-restricted analysis in Supplementary Table 8 used the same observations because all imaging wells were in rows B–F. They used separate bootstrap draws for the confidence intervals. The two-day analysis also used the same truncated-image rule (Supplementary Table 1).

#### Image assignment and tracking sensitivity

The acquisition ledger contained 369, 371, 369 and 361 positions on days 0–3, including positions outside the segmented series. We joined each of the 304 visits in the complete cohort to a unique acquisition using well, visit and image identifiers. The outer volumes, nuclear sums and counts agreed with the exported measurements at the reported precision. We compared the lateral stage coordinates for each follow-up with all day 0 positions in its well. The maximum displacements on days 1, 2 and 3 were 10.0, 76.5 and 95.2 μm.

The proximity screen flagged the higher-numbered field when two positions in the same well and visit were less than 200 μm apart laterally and less than 150 μm apart axially. For E8_T02 the baseline field was TP02 and both later fields with blank automated distances were TP05. We used the coordinates to check the recorded links without changing any assignments or flags. The analysis included images from folders restored after a day 3 frame assignment error. The ledger does not identify these images. The restrictions in Supplementary Table 9 test positional consistency. They cannot detect a misfiled image with a valid position label. Supplementary Data 5 provides both sets of distances.

#### Depth and position within the parent tissue

The median fraction of detected nuclei in the upper axial half of an organoid was 0.420 in tissues up to 160 μm thick (92 images), 0.314 above 160 and up to 200 μm (123 images), and 0.269 above 200 μm (141 images). These groups include repeated acquisitions. Both tissue architecture and depth-dependent detection can affect the fractions.

For each organoid, we split detected nuclei at their median 3D distance from its centroid, recalculating the split at each visit. All three size percentiles fell in both radial groups in the same 11 of 11 treated organoids and two of nine vehicle organoids. For the axial comparison, the same nuclear instances also had to match records with centroid coordinates and their parent’s axial bounds at both visits. Five treated organoids from three wells and six vehicle organoids from four wells qualified. We split nuclei at the axial midpoint of their parent mask at each visit. Each comparison used that organoid’s own day 0 distribution as its reference.

#### Changes in the nuclear-volume distribution

At 10 μM, median day 3 fold changes across the 11 organoids were 1.00 for detected nuclear count and 0.67 for mean volume per detection. The table below gives the number of organoids whose 10th, 50th and 90th percentiles of detected nuclear volume all fell between baseline and day 3. The last two columns give the median across organoids of the day 3-to-baseline ratio for the 50th percentile. The separate day 1-to-day 2 analysis of summed nuclear volume appears in Supplementary Table 3.

| Detected nuclei | All three fell 10 μM | All three fell Vehicle | Median ratio 10 μM | Median ratio Vehicle |
| --- | ---: | ---: | ---: | ---: |
| All | 11/11 | 4/9 | 0.462 | 0.789 |
| Nearer the centroid | 11/11 | 3/9 | 0.507 | 0.797 |
| Farther from the centroid | 11/11 | 4/9 | 0.493 | 0.900 |
| Lower axial half | 5/5 | 2/6 | 0.509 | 0.847 |
| Upper axial half | 1/5 | 1/6 | 0.668 | 0.686 |

In all five treated organoids eligible for the axial analysis, the median fell in both halves. In the upper half, the $10^{th}$ percentile fell in two and the $90^{th}$ in four of the five. Median-volume fold changes there were similar in treated and vehicle organoids. These within-organoid distributions use independent sets of nuclear detections at each visit. The drug-plate acquisitions lacked registered, independent 3D nuclear boundaries for a depth-specific volume-error measurement.

#### Sensitivity of count, growth and shape estimates

The exploratory day 1 count contrast pooled 0.5, 1 and 2.5 **μM**. Among complete tracks (26 treated and nine vehicle organoids), the ratio of count fold changes relative to vehicle was 0.846 (12 treated and 4 vehicle wells, 95% CI, 0.780–0.919, two-sided Welch’s $t$-test, $t(9.81)=-4.54$, $P = 0.00113$). Across all eligible day 1 pairs (42 treated and 12 vehicle organoids), the ratio was 0.860 (15 treated and 5 vehicle wells, 95% CI, 0.801–0.924, $t(10.59)=-4.64$, $P = 0.00079$). The whole-organoid volume ratio in all pairs was 1.01 (95% CI, 0.92–1.11, $t(7.54)=0.31$, $P=0.76375$). Omitting each vehicle well in turn gave count ratios of 0.831–0.864 in the complete cohort and 0.846–0.879 in all eligible pairs. The reported probabilities are unadjusted.

For total growth inhibition (Fig. 5f), the 95% percentile intervals were 2.03–7.22 μM for summed nuclear volume and 20.91–47.82 μM for whole-organoid volume. For these individual intervals, the analysis assigned 0.001 μM to crossings below the tested range and 1,000 μM to curves without a crossing through 50 μM. Both crossings fell within the tested range in 4,873 of 5,000 paired resamples (97.46%). The confidence interval for the ratio (3.79–17.06) used these 4,873 resamples.

Mean occupied axial thickness was outer-mask volume divided by projected area. The organoid in Fig. 5a had a flattened basal surface. Applying the flat-base exclusion at either baseline or day 3 removed two of the ten organoids at 50 μM, with all four wells still represented. The geometric mean thickness relative to baseline was 0.816 after exclusion and 0.825 in the full group. The area–volume classification in Fig. 5b retained all ten organoids with paired measurements of all three readouts.

#### Sensitivity of the paired changes to well weighting

Fold changes compare day 2 with day 1 for the same organoids in Fig. 4c–f. We used nine organoids in four vehicle wells, ten in four wells at 5 μM and eleven in five wells at 10 μM. Values are geometric means with 95% percentile CIs from 10,000 draws. Each draw sampled wells within dose and organoids within each drawn well.

| Doxorubicin | Equal weight per | Outer volume | Summed nuclear volume |
| --- | --- | --- | --- |
| Vehicle | Organoid | 1.363 (1.200–1.529) | 1.155 (1.040–1.261) |
| Vehicle | Well | 1.342 (1.208–1.501) | 1.148 (1.057–1.246) |
| 5 μM | Organoid | 1.145 (1.034–1.252) | 0.850 (0.732–0.983) |
| 5 μM | Well | 1.166 (1.053–1.262) | 0.888 (0.751–1.041) |
| 10 μM | Organoid | 1.044 (0.957–1.140) | 0.715 (0.640–0.808) |
| 10 μM | Well | 1.058 (0.972–1.140) | 0.723 (0.645–0.811) |

At 5 μM the interval for the nuclear sum included one when wells received equal weight. At 10 μM the interval remained below one under both weighting schemes. Both outer-volume intervals at 10 μM included one. The counts in Fig. 4b describe how often both changes occurred in the same tissue. The means here also depend on the magnitude of each change.

#### Growth rate inhibition based on volume

The two doses below illustrate Fig. 4g. We normalized day 2 growth since baseline to the corresponding vehicle growth for each compartment. We subtracted nuclear GR from outer GR in each draw before calculating the interval. Supplementary Table 7 gives all seven doses.

| Doxorubicin | Outer volume | Nuclear sum | Outer minus nuclear |
| --- | --- | --- | --- |
| 5 μM | 0.79 (0.44–1.61) | 0.31 (−0.07–0.99) | 0.48 (0.17–0.96) |
| 10 μM | 0.49 (0.23–1.03) | −0.07 (−0.26–0.11) | 0.56 (0.38–1.02) |

#### Prediction of day 3 ATP in held-out wells

We fitted ordinary least squares models to 37 wells and predicted the remaining well, repeating this for all 38 wells with day 2 data. The outcome was log background-corrected ATP luminescence on day 3. Baseline load was the number of distinct imaging positions on day 0 times the geometric mean cell-layer volume in the well. We calculated outer GR from the training vehicle group and used the mean log nuclear-volume fold change in each well as the added predictor.

| Predictors in the base model | Base RMSE | With nuclear sum | Lower error |
| --- | --- | --- | --- |
| Dose, baseline load and outer GR | 0.666 | 0.697 | 18/38 |
| Baseline load and outer GR | 0.840 | 0.713 | 19/38 |

RMSE denotes root mean squared error on the natural log scale. The last column counts wells with smaller absolute errors after adding nuclear volume. With baseline load and outer growth alone, the nuclear response reduced RMSE from 0.840 to 0.713. Including concentration in both models reversed this pattern. Supplementary Table 14b also reports the result for held-out rows.

#### Guide to source data and analysis software

Each well received one treatment. Organoid and well identifiers link visits and readouts across files. Supplementary Software is a single archive. Its README gives the command to run all parts.

#### Supplementary Data 1

Outer and nuclear volume fold changes from day 0 for 76 complete tracks.

#### Supplementary Data 2

Fitted curves, resampling distributions and summaries for Figs. 3 and 4 and Supplementary Fig. 1. The main and broader cohorts overlap.

#### Supplementary Data 3

Visit-level measurements for 76 organoids (304 rows). Volumes are in $\mu m^3$. Both axial sums are available for 76 tracks through day 2 and 48 through day 3. Empty fields indicate missing values.

#### Supplementary Data 4

Detection scores, HT and ATP readings, daily measurements, geometry, selection records, extended tracks and paired wells (Fig. 3f). Horizontal patch positions encode group membership only. For Fig. 5b,c, use the 85 rows in Fig5_geometry.csv with day set to 3 and nuc_ok set to True. For Fig. 5c, divide volume_fold by area_fold raised to the power of 1.5 and aggregate by well as described in Methods. Panels d and e show the corresponding dose groups.

#### Supplementary Data 5

Sharpness counts, 456 visit pairs, prediction inputs, results for Tables 11–14 and paired fits for Figs. 2f and 5f. The verification folder includes acquisition coordinates, links, ATP readings, day 1 counts and outer volumes, the separate Fig. 1b example and the corresponding checks.

#### Supplementary Software, part 1

Daily fits, bootstrap intervals, observation windows and growth rates from Supplementary Data 1. Supplementary Data 2 includes the extended-cohort results.

#### Supplementary Software, part 2

Verification of 456 fold changes, axial comparisons, size filters, well weighting, missing automated distances, paired wells and vehicle omissions from Supplementary Data 1 and 3.

#### Supplementary Software, part 3

Cohort selection, axial and curve analyses, within-well contrasts, ATP models and endpoint refits from Supplementary Data 1, 3, 4 and 5. The TGI analysis labelled Fig. 5e in the two READMEs (Supplementary Data 5 and Supplementary Software, version 1.0.0) and Fig5e in the output corresponds to Fig. 5f here.

#### Additional source checks

The source_checks.py script verifies lateral matching, refits the two restricted cohorts, checks ATP background subtraction and reproduces the day 1 well contrasts.

Supplementary Data 1–5 and the Python analysis scripts are also available on GitHub (version 1.0.0, https://github.com/BMOLKAIST/organoid-drug-sensitivity). The scripts run directly on the exported measurements.
