## Supplementary Data 2 for "Holotomographic estimation of doxorubicin sensitivity from summed nuclear volume in living colorectal cancer organoids": README.txt

Supplementary Data 2
Holotomographic estimation of doxorubicin sensitivity from summed nuclear volume in living colorectal cancer organoids

The complete set contains 76 organoids from 33 wells, including nine controls from four wells. All measurements are from one line, plate and compound. Doses are in micromolar units. The study is exploratory. Each record in Supplementary Data 1 is one organoid. Volume columns contain fold changes from that organoid's own day 0 scan.

Figure 3 and Supplementary Table 5
same_cohort_IC50.csv gives the matched fits. Blank estimates or intervals indicate an observed fit with at least one midpoint outside the tested range. An unreported midpoint should not be substituted with the highest dose. The interval estimates for reportable midpoints and ratios use all 4,000 resamples, including extrapolated refits. The column bootstrap_in_range counts samples in which all required midpoints were between 0.5 and 50 micromolar. The two primary ratios are nuclear_D2_over_D3 and outer_over_nuclear_D3.
observed_responses.csv gives the geometric means plotted by dose as a percentage of vehicle. readout_curves.csv contains the model curves in the same units. The model was fitted to individual organoids.
paired_ratios.csv contains the two ratios in matched resamples. The first is nuclear day 2 divided by nuclear day 3. The second is outer day 3 divided by nuclear day 3.
row_and_well_checks.csv contains one full-cohort fit and refits omitting each row or well in turn. Dose and column coincide on this plate.

Figure 4 and Supplementary Tables 4, 6 and 7
paired_windows.csv records mutually exclusive classifications by dose, unit and threshold. D1_D2 and D0_D3 are marginal totals. "Only" means the criteria were met for just the indicated window. Pool rows with dose greater than zero for the treated totals.
volume_gr_results.csv contains the estimates and pointwise 95% percentile intervals for the baseline to day 2 comparison and each successive interval. "gap" is outer GR minus nuclear GR within a paired draw. draws_used counts draws with positive log vehicle growth for the required compartment or both compartments for the paired difference. Finite precision in the normalized source file can affect decimal places beyond those shown.

Supplementary Figure 1 and Supplementary Table 1
paired_potency.csv contains the archived nuclear-volume fits for the complete and extended cohorts. 3de_complete.csv and 3de_extended.csv give day 2 and day 3 fitted concentrations and the ratio in each of 4,000 resamples. The extended cohort includes partly captured images and overlaps the complete cohort. The 38 additional tracks are not part of Supplementary Data 1. The archived resamples are supplied for visualization. They are not independent observations.
