## Supplementary Data 4 for "Holotomographic estimation of doxorubicin sensitivity from summed nuclear volume in living colorectal cancer organoids": README.txt

Supplementary Data 4
Holotomographic estimation of doxorubicin sensitivity from summed nuclear volume in living colorectal cancer organoids

All concentrations are initial doxorubicin concentrations in micromolar units. A dose of zero indicates vehicle. Day 0 is the baseline visit. Each well is identified by its plate address. The track and organoid_id columns refer to the same within-study identifiers. Read missing values as unavailable. All drug-response comparisons concern one plate.

Study populations and source tables

selection.csv records membership at the organoid level. It contains the 120 candidates on the follow-up list, of which 115 were selected and five had incomplete segmentation at selection, and one additional day 3 replacement in a vehicle well. Nuclear day flags indicate positive, eligible baseline–visit pairs. fixed_76 requires all visits. extended_114 allows partial capture at either paired visit. The extended cohort overlaps the complete cohort.

Fig2d_1.csv and Fig2d_2.csv contain pooled F1 scores for the three detection models. Fig2d_3.csv gives the pooled scores by image sharpness. Fig2d_4.csv gives the 29 plotted scores at figure precision. The x values are display positions within low, middle and high sharpness groups, not measurements of sharpness. These four tables reproduce the plotted summaries. They do not contain individual 3D masks, matching records or the raw sharpness measurements needed to recompute the correlation.

Fig2f_shared.csv contains the 34 paired wells. ht_fc is the geometric mean of the nuclear fold changes in that well. ht_pct is the percentage of the geometric mean across the five shared vehicle wells. atp_pct is the percentage of the arithmetic mean of the same five vehicle wells. These values use the precision of the source table.

Fig5_geometry.csv contains projected area and outer volume relative to baseline, their ratio as relative thickness, the flat-base exclusion flag and nuclear measurement status. volume_fold is the outer-mask fold change from the geometry export. Use the common day 3 nuclear cohort in FigS2_HT.csv for the total growth inhibition analysis. The eligible samples for panels b and e share 85 organoids.

FigS1_paired.csv provides two follow-ups for each of 114 organoids in the broader paired set. FigS2_HT.csv contains the daily eligible nuclear measurements for days 1, 2 and 3, including 86 organoids on day 3. The suffixes __d0, __dt and __fc indicate baseline, follow-up and follow-up divided by baseline. nuc_in_vol_sum is the total volume of detected nuclei assigned to the organoid and org_volume is outer volume, both in cubic micrometres. nuc_in is the number assigned.

FigS2_ATP.csv gives the two background-corrected luminescence readings per well, their mean in relative light units and the percentage of the six vehicle wells for the full set of 45 wells.

Companion table supplied separately as Supplementary Data 3

The 304 rows give visit-level measurements. The suffix _um3 denotes cubic micrometres. count refers to detected nuclear instances. ge100, ge200 and ge300 denote sums after excluding instances smaller than the indicated volume. lower and upper refer to sums in each axial half. The four _d12 flags apply jointly to days 1 and 2 for a given organoid and repeat across its rows. A value of one means the additional check was passed. sameParentOK requires a single parent assignment. edgefree requires neither axial boundary to be touched. flagfree requires no segmentation flag in either baseline-to-visit pair. tight requires a measured position distance of at most 30 micrometres at both visits. xy_link_um is the recorded lateral distance from baseline. Day 0 is set to zero by definition. Two empty follow-up distances occur in E8_T02.

Derived files produced by Supplementary Software, part 2

size_filter.csv gives the refitted nuclear IC50 values and both dimensionless ratios. A cutoff of zero retains all detections. axial.csv gives unnormalized day 2 / day 1 ratios for the upper and lower halves. strict marks passage of all four checks. wells.csv lists both raw groups and treated wells after readout-specific normalization to the four vehicle wells. dose_means.csv gives geometric means across wells. The size response times the count response divided by 100 recovers the nuclear response. equal_well_fit.csv contains equal-well fits and ratios. nan denotes that the midpoint falls outside the tested range. contrast.csv gives the strict directional and threshold counts with no omissions and after removing each vehicle well. link_check.csv gives the estimates excluding the track with two missing automated distance entries. For every ratio, time means nuclear day 2 / nuclear day 3 and readout means outer day 3 / nuclear day 3. The 45, 50 and 55 percent comparisons require the nuclear percentage to be strictly below the reference and the outer percentage to be strictly above it.
