## Supplementary Data 5 for "Holotomographic estimation of doxorubicin sensitivity from summed nuclear volume in living colorectal cancer organoids": README.txt

Supplementary Data 5
Holotomographic estimation of doxorubicin sensitivity from summed nuclear volume in living colorectal cancer organoids

These files accompany Supplementary Tables 9 and 11–14 and Figs. 2d–f, 3f,g and 5e. Supplementary Software, part 3 contains the reproduction commands. Part 3 reads the three input tables in inputs/. The additional source checks also use the verification directory.

Conventions
All drug concentrations are initial doxorubicin concentrations in micromolar units (uM). A concentration of 0 identifies vehicle. The first day 0 scan is the baseline. Well addresses identify treatment units on one plate. A track identifies one organoid imaged repeatedly. Organoids in the same well share treatment and individual nuclei are segmented again at each visit. The cohorts overlap. The resampling intervals describe variation within this plate.
N denotes summed volume of detected nuclei and O denotes outer organoid volume. The number after each letter is the visit day. FC is a fold change relative to baseline, and pct is the percentage of the corresponding same-day vehicle reference. In potency.csv N2, N3 and O3 refer to concentrations at an absolute response of 50% of vehicle. In contrasts.csv and continuous.csv they refer to measured responses. NR indicates a crossing outside the tested range or no crossing. NA means unmeasured or outside the scope of the analysis.

Input tables
inputs/pair_checks.csv contains all six visit pairs for each of 76 tracks (456 rows). The two volume columns are end/start ratios for the nuclear sum and outer volume. sameParentOK requires a single parent assignment, edgefree excludes axial boundary contact, flagfree excludes segmentation flags and tight requires a recorded lateral distance from baseline of at most 30 micrometres at follow-up. Supplementary Table 9 defines the checks. The strict cohort requires all four checks on every pair.
inputs/ATP_inputs.csv contains 38 day 2 imaging wells. x and n are the mean log fold changes in outer and summed nuclear volumes within each well. load_vol is estimated baseline tissue load in cubic micrometres and rlu_bs_mean is the mean background-corrected day 3 luminescence in relative light units. The models use natural logarithms, indicator variables for the positive doses and vehicle growth calculated within each training set.
inputs/sharpness_counts.csv gives numbers of patches, observed ranges of the mean Laplacian variance and pooled counts in three sharpness groups in one annotated organoid. The individual patch scores in Supplementary Data 4 have group-specific plotting positions. The continuous sharpness values paired with those scores are unavailable. Detection F1 does not measure recovery of summed volume.

Results
results/sharpness.csv reproduces pooled precision, recall and F1 for Fig. 2d. results/track_qc.csv gives pass indicators for the day 1–2 pair, day 0–3 pair and all six pairs.
results/potency.csv and models.csv give organoid- and well-weighted fits and curve diagnostics. primary denotes the 76 complete tracks, all_visits_QC the 42 strict tracks, extended_114 the broader group allowing truncated images, D0_D3_QC the 57 tracks passing the endpoint checks and eligible_86 the day 3 eligible set. The absolute crossing uses 50% of vehicle even with a nonzero fitted lower limit. The interpolation uses adjacent geometric means on the log concentration axis. Omission of 50 uM restricts the range to 0.5–20 uM.
results/axial_fit.csv, axial_dose.csv, axial_raw.csv and axial_weights.csv give regional estimates, vehicle-normalized responses, fold changes before vehicle normalization and alternative weights for the upper half. The complete four-visit regional set comprises 48 organoids. results/bias_scenario.csv evaluates hypothetical recovery fractions for treated day 3 samples alone. These fractions are assumptions, not measured errors.
results/dose.csv contains geometric means with equal weight for each well within dose. results/contrasts.csv counts treated wells with a lower nuclear response and those spanning 50% of vehicle. Its last column weights individual wells equally. results/threshold10.csv changes the set of treated and vehicle tracks separately at 10 uM.
results/continuous.csv gives the Fig. 3g comparison and the temporal comparison. In the equal_7 rows each positive dose carries one seventh of the weight after averaging log ratios within dose. Both readouts use the same resampled wells. Each draw resamples a common vehicle set for all doses. The intervals use 20,000 draws.
results/paired_atp.csv, atp.csv and atp_loo.csv provide 34 shared wells, correlations and omission checks. results/atp_day2.csv contains prediction errors across 38 day 2 wells when withholding individual wells or whole rows. The sets of imaging wells differ by visit.

Endpoint refits
endpoints/endpoint_estimates.csv gives point estimates, 95% percentile intervals and numbers of draws for Figs. 2f and 5e. endpoints/shared_well_draws.csv contains 5,000 paired IC50 refits. endpoints/TGI_draws.csv contains 5,000 paired zero-growth estimates. A value of -inf denotes a crossing at or below the first positive concentration and nan denotes no estimable crossing above it. Individual TGI percentiles assign 0.001 and 1,000 uM to the two tails, respectively. The TGI ratio uses only the 4,873 draws in which both crossings were finite. The HT estimate for Fig. 2f weights each shared well equally in the day 3 eligible cohort. Fig. 3c–e weights individual organoids in the complete cohort.


Source checks

The verification directory supplies the additional inputs. verification/expected contains the five CSV results of source_checks.py. Each data file has a header row. Distances are micrometres. The field day counts observation visits after the first scan. Initial concentration is in micromolar units. All positions belong to one plate.

stage_positions.csv gives the 1,470 recorded positions from all four days, including fields that did not enter the analysis. image_id identifies an acquisition within a visit and well. A field index may change between visits. It is not an organoid identifier.

tracking.csv links 304 visits to 76 organoid identifiers in Supplementary Data 3. The original automated distance is blank twice for E8_T02. recomputed_xy_um uses the coordinates for the selected record and its assigned day 0 field. nearest_day0_distance_um uses all day 0 candidates in the same well. A value of 1 for nearest_baseline indicates that the assigned field is a nearest neighbour. preliminary_proximity_flag marks a field flagged during the within-visit proximity screen, and other_field gives the paired field. Link checks do not verify image content. The records cannot identify the scans affected by manual recovery on day 3.

ATP_readings.csv gives 90 uncorrected sample readings and ten readings from five blank wells. Each of two reads has its own background. The raw_RLU field is the value transcribed from the spreadsheet before blank subtraction. Reagent-only wells were not used. Offset is in minutes from the first read. The original reader file was not retained.

day1_contrast.csv gives nuclear counts and outer volumes for 54 eligible day 1 pairs at vehicle, 0.5, 1 or 2.5 micromolar. The complete_cohort flag marks the 35 organoids also included in the four-visit series. Volumes are in cubic micrometres.

Fig1b_volumes.csv describes the separate, hollow colorectal cancer organoid used for the upper right panels of Fig. 1b. Volumes are in millions of cubic micrometres. The concentration is from a distinct experiment and does not enter the response fits.

Expected files
positions.csv counts links and gives maximum displacements by visit. refits.csv contains the IC50 estimates, paired ratios, treated-well counts and dose-balanced ratios for the complete and two restricted cohorts. ATP.csv verifies blank subtraction against FigS2_ATP.csv. contrasts.csv reports the two-sided Welch analyses and the range after each single vehicle-well omission. atp_models.csv compares the same 38 held-out wells with and without concentration in the model.
