## Supplementary Software for "Holotomographic estimation of doxorubicin sensitivity from summed nuclear volume in living colorectal cancer organoids": README.txt

Supplementary Software
Holotomographic estimation of doxorubicin sensitivity from summed nuclear volume in living colorectal cancer organoids

Reproduce the analyses from exported measurements

Version 1.0.0
https://github.com/BMOLKAIST/organoid-drug-sensitivity/releases/tag/v1.0.0

Use Python 3.11 or later, NumPy >=1.26,<3 and SciPy >=1.12,<2. Tested with Python 3.14.0, NumPy 2.5.5 and SciPy 1.18.1 on macOS. All scripts run on a CPU. No microscope, network access after installation or commercial image-analysis software is needed for these calculations.

1. Extract this archive. From the directory containing run_all.py create a subdirectory called data.
2. Copy Supplementary-Data-1.csv, Supplementary-Data-2.zip, Supplementary-Data-3.csv, Supplementary-Data-4.zip and Supplementary-Data-5.zip into data. Keep the ZIP files compressed. Data 2 supplies reference outputs. The other four files supply the inputs.
3. Use a new path for the output directory on every run. With Python 3.11 or newer installed, run

python3 -m pip install "numpy>=1.26,<3" "scipy>=1.12,<2"
python3 run_all.py data new_results

Alternatively, run the following command with uv. The first run may need to download NumPy and SciPy.

uv run --no-project --script run_all.py data new_results

Output map

The supplied data are the example inputs. The subdirectories contain their own instructions for individual components. The driver places the standard output of each script in a .log file. Compare the generated CSV files with the following tables. Numerical optimizers may give small differences across platforms.

part1   paired/           Seven corresponding CSV files in Supplementary Data 2. The two text reports describe daily fits and time windows.
part2   derived/          Seven CSV files in derived/ in Supplementary Data 4.
part3   results/          Seventeen CSV files in results/ in Supplementary Data 5.
part3   endpoints/        Three CSV files in endpoints/ in Supplementary Data 5.
source_checks.py   source_checks/   Five CSV files in verification/expected/ in Supplementary Data 5.

Check the point estimates before interpreting the uncertainty intervals. The nuclear-volume estimate is 21.75 micromolar on day 2 and 7.40 on day 3 in 76 organoids from 33 wells. The corresponding day 3 outer estimate is 25.01. In the coordinate check, all 228 follow-up records match the nearest baseline XY location in the same well. The 72-track filter retains all 33 wells and gives 22.84, 8.03 and 29.08 micromolar. It differs from the 42-track analysis that also filters image quality. All results are conditional on the single plate.

Data and code

The five data files and the Python scripts are publicly available from the release linked above. The scripts use exported measurements from TomoAnalysis 3.0 (Tomocube Inc.). For questions about reuse, contact the corresponding author (yk.park@kaist.ac.kr).
